# Novelty Reveals Functionally Distinct Hippocampal Inhibitory Populations

**DOI:** 10.64898/2026.11.27.769766

**Authors:** Gerardo Molina, Moises Arriaga, Edward B. Han

**Affiliations:** Department of Neuroscience, Washington University School of Medicine, St. Louis, MO, USA; Department of Biomedical Engineering, Washington University, St. Louis, MO, USA

## Abstract

Systems that integrate new information with existing knowledge must balance plasticity and stability. One solution may be segregated circuits specialized for either stability or plasticity. To probe circuit structure during learning, we imaged neuronal activity as mice moved from a familiar virtual environment to a new one, focusing on parvalbumin-expressing (PV^+^) interneurons, which provide powerful somatic inhibition. Average PV^+^ activity decreased on first exposure to the new environment, but modulation varied widely across cells. We split the population into “highly suppressed” and “less suppressed” cells. Strikingly, cells that would become highly suppressed were already strongly correlated with each other in the familiar environment, forming a shared subnetwork. Both classes were similarly distributed across hippocampal layers, suggesting they do not align with classic PV^+^ subclasses. Their coding properties differed: highly suppressed neurons were biased toward the track end in the familiar environment, whereas less suppressed neurons showed backward shifting, like some pyramidal neurons. Familiar environment properties predicted cell class and, in highly suppressed cells, the magnitude of suppression. These results reveal two functional PV^+^ networks, suggesting complementary roles in novelty where strong suppression of one may disinhibit pyramidal neurons to promote plasticity, while intact activity in the other may maintain stability.

## Introduction

Learning systems must balance the ability to incorporate new information with the need to preserve existing representations. This tradeoff between plasticity and stability is readily apparent in the hippocampus, which is critical for forming and updating spatial maps and episodic memories. When an animal encounters a novel environment, hippocampal circuits must form a new spatial map while maintaining enough network stability to support ongoing processing and behavior. How this balance is achieved at the circuit level remains an important unanswered question.

Inhibitory interneurons are well poised to regulate this balance because they strongly control pyramidal neuron excitability, network oscillations, and synaptic plasticity (Pelkey et al., 2017). Among these interneurons, parvalbumin (PV)-expressing cells are a prime candidate for network control since they provide powerful perisomatic inhibition (Gulyás et al., 2010; Lee et al., 2014). Several lines of work suggest that inhibition broadly and PV^+^ interneurons in particular can be dynamically modulated during learning and experience-dependent plasticity (Dupret et al., 2013; Khan et al., 2018; Valero et al., 2025). Reductions in PV-mediated inhibition have been proposed to facilitate plasticity by disinhibiting principal cells and increasing the flexibility of network responses, as well as disrupting neuronal synchrony and oscillations (Donato et al., 2015, 2013; Karunakaran et al., 2016; Kriener et al., 2022).

Although PV^+^ interneurons are often discussed as a single class, classical anatomical and physiological studies have established substantial diversity within the PV^+^ population. In the hippocampus, PV-expressing cells include basket cells targeting the soma, axo-axonic cells which inhibit the axon initial segment, and bistratified neurons that target the proximal dendrites. In contrast, much less is known about the functional diversity of PV^+^ interneurons during behavior. Prior work in hippocampus and other brain regions suggests that genetically defined interneuron classes can contain substantial heterogeneity in activity patterns, behavioral modulation, and experience-dependent plasticity (Forro and Klausberger, 2023; Green et al., 2023; Khan et al., 2018; Lagler et al., 2016). Work from our lab identified opposite patterns of activity regulation by locomotion in both PV and somatostatin-expressing neurons, even producing anticorrelated activity in the same cell types (Arriaga and Han, 2017).

In a follow up to this work, we investigated the functional structure of inhibitory networks by pushing the system even further by exposing mice to new environments (Arriaga and Han, 2019). Novel environments are associated with enhanced learning and wholesale reorganization by remapping of hippocampal spatial maps. We found surprising functional diversity and consistent inhibitory network structure in how somatostatin (SST)-expressing neurons responded to novel environments. In this work, we looked for inhibitory structure in the response of PV^+^ neurons to a new environment.

Here, we examined the activity of hippocampal PV^+^ interneurons as mice transitioned from a familiar virtual environment to an initially novel one across multiple days of experience. In previous work, we found that average PV^+^ neuron activity decreases in the new environment, consistent with the idea that reduced inhibition may promote plasticity through disinhibition. At the same time, however, individual PV^+^ cells showed substantial heterogeneity in their responses, with some neurons strongly suppressed and others much less affected. This heterogeneity raised the possibility that the average population response masks distinct functional subnetworks within the PV^+^ population.

In the present study, we show that novelty-related suppression identifies two functionally distinct PV^+^ networks. A subset of PV^+^ interneurons was strongly suppressed in novel environments, whereas another subset was less suppressed. Strikingly, these groups were already distinguishable in the familiar environment: cells that later became highly suppressed were more strongly correlated with one another, forming a shared subnetwork of activity, and displayed distinct spatial coding properties. By contrast, the two groups were similarly distributed across hippocampal layers, suggesting that their functional organization does not align simply with anatomically defined PV^+^ subclasses. These findings support a model in which dissociable inhibitory PV^+^ networks make complementary contributions to hippocampal processing during novelty, with one network preferentially suppressed to permit plasticity and another remaining relatively active to help preserve circuit stability.

## Materials and Methods

Procedures used were previously described (Arriaga and Han, 2019, 2017)

### Animals

Parvalbumin expressing interneurons were labeled using a heterozygous (+/-) cre-driver line, Pvalbtm1(cre)Arbr/J (PV-cre; Jackson Labs) in a C57Bl/6J genetic background. The experimental protocol was approved by the Washington University Animal Care and Use Committee.

### Viral injections and hippocampal window implantation

Mice of 2-4 months were injected with a cre-dependent GCaMP6f (AAV1.Syn.Flex.GCaMP6f.WPRE.SV40, Penn Vector Core, University of Pennsylvania, 1.71 x 10^13^ genome copies, diluted 1:1–1:4 with PBS,∼50 nL total volume) using adeno-associated virus 1 (AAV). A craniotomy was performed on anesthetized (isoflurane) mice above the target site (-1.8 ML, -2.0 AP) and a beveled micropipette was slowly lowered (-1.3 DV) into the target site, left CA1. Virus was pressure-injected, and the incision was then resealed using Metabond (Parkell) and a headplate.

Mice recovered for 1-3 weeks while simultaneously being water restricted to ∼78% original body weight. Mice were again anesthetized, and the headplate removed to perform a larger craniotomy (2.8mm). The cortex above the hippocampus was aspirated and a small metal imaging cannula was implanted. The remainder of the site was covered using Metabond and a head plate and light cup were placed to secure the imaging site.

### Two-photon imaging

4-6 planes were imaged as described previously (Moises Arriaga, 2017) with an equivalent 5.2 Hz imaging for 6 planes and 7.8 Hz imaging for 4 planes, using an electric tunable lens to serially jump to different imaging depths (ETL; Optotune, EL-10–30-NIR-LD), using 920nm light at ∼25mW on a Neurolabware two-photon microscope with Scanbox software.

### VR track running behavior

Visual virtual reality was presented in a closed-loop manner using ViRMEn. Mice controlled virtual position by running on an air-suspended spherical treadmill tracked using a G400 logitech mouse configured in LabView (National Instruments) to read forward and yaw ball speed. The virtual world was projected on a semi-cylindrical projection screen (1ft radius, centered and spaced ∼30 cm from the head fixed mouse position). Projectors were set on minimal brightness and the setup was enclosed to block ambient light and noise.

Mice performed a navigation task in which they received small water reward (∼4uL) at alternating ends of a 180 cm linear VR track. Mice were trained until they achieved an average performance of at least 2 water rewards per minute for five consecutive days, after which the new environment experiment was performed. This consisted of 7 minutes of the environment they were trained on (Familiar or fam), then immediately switched into a novel environment (new) in which they were asked to perform the same end to end task, then back into the familiar environment for 7 more minutes (fam’). Fam’ data was not analyzed for this paper. This experiment was performed for 5 consecutive days using the same new environment.

### Data Analysis

Movies were motion registered using Suite2p nonrigid video correction software. Regions of interest were then extracted using custom code to identify consecutive pixels with SD > 1.5 and area > 90 μm^2^. Overlap in regions of interest and unresponsive (skewness in dF/F < 0.3) cells were manually removed. Regions of interest for neuropil were created using an annulus of radius 5 to 20 μm around the cell, excluding other regions of interest. Regions of interest were tracked across days using custom written software or registers2p (ref) to manually register the mean image per plane per day and detect overlap > 50% of region of interest.

Photobleaching effects were removed by fitting a second order polynomial to the neuropil subtracted fluorescence (F-0.8*F_neuro_) in the familiar condition. A separate second order polynomial was fit to the neuropil subtracted traces in new. These fits were subtracted from each condition separately. Subtracted fluorescence from the new environment was then stitched to the familiar trace by adding a dc offset such that the average of the first five frames of new and last five frames of familiar were equal. This was done to ensure that fluorescence traces would remain undistorted and comparable across epochs. The 8th percentile value of the entire trace was then subtracted from the fluorescence and the result was divided by the 8th percentile to result in units of ΔF/F. Additionally, the neuropil coefficient (-0.8) was varied to test the effect on activity correlation. Another means of neuropil subtraction, FISSA toolbox (Keemink et al., 2018), was used on the familiar environment fluorescence to test the effect on activity correlation.

Percent change is defined as the averaged activity in new excluding a 90 second transitional period from familiar to new, minus the average activity in familiar, divided by the average activity in familiar. Otsu threshold was performed on a binned histogram of the percent change of all cells with a bin of 5.5% using the matlab function otsuthresh.

### Behavior Analysis

Ball movement data, reward timing, and current VR position were all binned to match imaging frame rate. Task performance was calculated as the total number of rewards over the duration of the epoch. Total speed was calculated as the Euclidean sum of forward and rotational velocities. VR speed was calculated using the diff function of VR position in the y direction over time. Acceleration was approximated using the diff function in matlab of a 2 second window Gaussian smoothed version of total speed. All other behavioral data were additionally smoothed using a Gaussian window of 2 seconds for visualization but was not, unless otherwise specified, done for analyses.

Stopped time was defined as times when the mouse speed was less than 5 cm/s for greater than 1 second. Moving time was then considered as all not stopped time points. UP long runs were calculated to be stretches of times in which the mouse continuously moved greater than 5 cm/s in the UP direction for 150-160 cm. Moving bouts with <1 second interim were merged to relax the condition of a consecutive stretch of 150-160 cm. Long runs were then cut off at the point of the mouse receiving reward. DOWN long runs were found in the same manner only moving in the DOWN direction.

### Anatomical Analysis

Regions of interest were manually restricted to the soma of the cell selected. The mean image or z-stack were then used to locate the stratum pyramidale, where the outline of excitatory neuronal somata were evident. PV-expressing cells whose soma were outside of this region and above were categorized as stratum oriens cells. PV-expressing cells whose soma were inside of this regions were categorized as stratum pyramidale cells. No cells selected in these recordings had soma below the stratum pyramidale. Soma size was calculated as the sum of pixels of each region of interest and converted to μm. Cell pair distance was calculated using the centroids of regions of interest x,y, and z. Cell pairs with distances greater than 500 μm were not used for analysis. Shuffling was done by randomly permuting all suppression values while keeping anatomical data the same. This was done per mouse, excluding mice that had <=1 highly or less suppressed cells, leaving an N of 6.

### Generalized linear model

The generalized linear model was fit on fluorescent traces smoothed by a 2 second window gaussian using the smoothdata function. Inputs to the glm were: forward velocity, rotational velocity, total speed, acceleration calculated on speed, absolute value of acceleration total, rotational acceleration, absolute value of rotational acceleration, forward acceleration, absolute value of forward acceleration, VR speed, and VR acceleration, all smoothed by a 2 second gaussian window (speed was smoothed prior to calculating acceleration). Additionally a lag between the behavioral parameters and cell ΔF/F ranging from 0 to 3 seconds in 0.25 second increments was tested for best fit per cell. Lags delay the behavior inputs by these many seconds relative to fluorescence. For each lag a fit correlation (corrcoef between the fitted and original traces) is calculated. The fit with the highest correlation is kept for each cell. GLM fits are performed on familiar and new separately and optimized lag is tested for each separately. New GLM models excluded the first 90 seconds of data to avoid transition between environments. RMSE is calculated as the kfold 10 cross validated root mean squared error between ground truth and prediction. To prevent altering the dimensions of the data, traces are padded with NaNs at the beginning to match the appropriate lag.

### Spatial Tuning Curves

Tuning curves are calculated as averaged activity during all moving time points within 3cm binned portions of the track. End portions of the track (0-12cm and 168-180cm) were excluded for generating the tuning curves. UP and DOWN tuning curves are calculated using only the fluorescence during UP or DOWN longrun indices respectively. Tuning curves were normalized (rescaled from 0 to 1 per cell per epoch per day) for visualization only.

Center of mass was performed on the normalized tuning curves and defined as the first position that was greater than half of the cumulative sum from left to right.

Spatial information, SI, was calculating using the following equation:

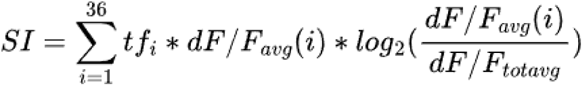

Where *tf_i_* is the fraction of total time spent in bin *i, dF/F_avg_*(*i*) is the average activity in a given bin. *dF/F_totavg_* represents the average activity over the entire time course. Spatial information was calculated only on UP or DOWN longrun indices.

### Logistic and Linear Models

Logistic and Linear prediction models of percent change were performed using matlab functions mnrfit and fitrlinear. Both were iteratively trained using a 10 fold validation. Original predictors included: average cell-cell correlation, average correlation to speed, average cell-cell correlation after subtracting the GLM fit, the distance to the five nearest cells, the average cell-cell correlation with the 5 nearest cells, soma area, soma eccentricity, the center of mass of tuning curves and spatial information of GLM subtracted traces in both the UP and DOWN directions, and the correlation between the UP and DOWN tuning curves. LASSO regularization was performed for both models using the matlab function lassoglm with 10 fold cross validation and a λ ratio of 1E-6.

The final models were then trained anew using only the remaining nonzero coefficient predictors.

### Statistics

Errorbar plots represent the mean and SEM. Two-sample t-tests were used by default with the exception of spatial center of mass which was median tested by a Wilcoxon rank-sum. Correlation plots were tested using Pearson’s correlation with the exception of cell-cell distance related plots where we performed Spearman’s Correlation. Multiple group comparisons were done using a one way ANOVA. Multiple comparisons were corrected using Bonferroni-Holm correction. Data were excluded (2 mice) from anatomical shuffling and later modeling as mice contained <=1 of either highly or less suppressed and would produce nonrandom results. Elsewhere, no data was excluded.

## Results

### Novel Environment Elicits Distinct Responses from PV Interneurons

To examine the functional diversity of parvalbumin-expressing (PV) interneurons in the CA1 region of the hippocampus, we employed two-photon calcium imaging and monitored the same cells stably over several weeks. We measured calcium activity in head-fixed mice navigating a virtual reality (VR) environment. Mice ran on a styrofoam ball floating on a cushion of air to control their movement through the VR world. Rotating the ball changed direction and forward running corresponded to forward movement in VR. Mice had to run to the end of the track to receive reward, then turn around and run to the other to end for another reward. To induce learning-related plasticity, we replaced the familiar VR world with a new world with distinct distal and proximal cues. This was done instantaneously after mice had spent 7 minutes in familiar environment (Fig. 1A). This protocol was repeated across five consecutive days, with the same New environment. This manipulation induces remapping of place cells, where old place fields disappear and new ones appear, consistent with the generation of a new spatial map corresponding to the new environment.

**Figure 1.**
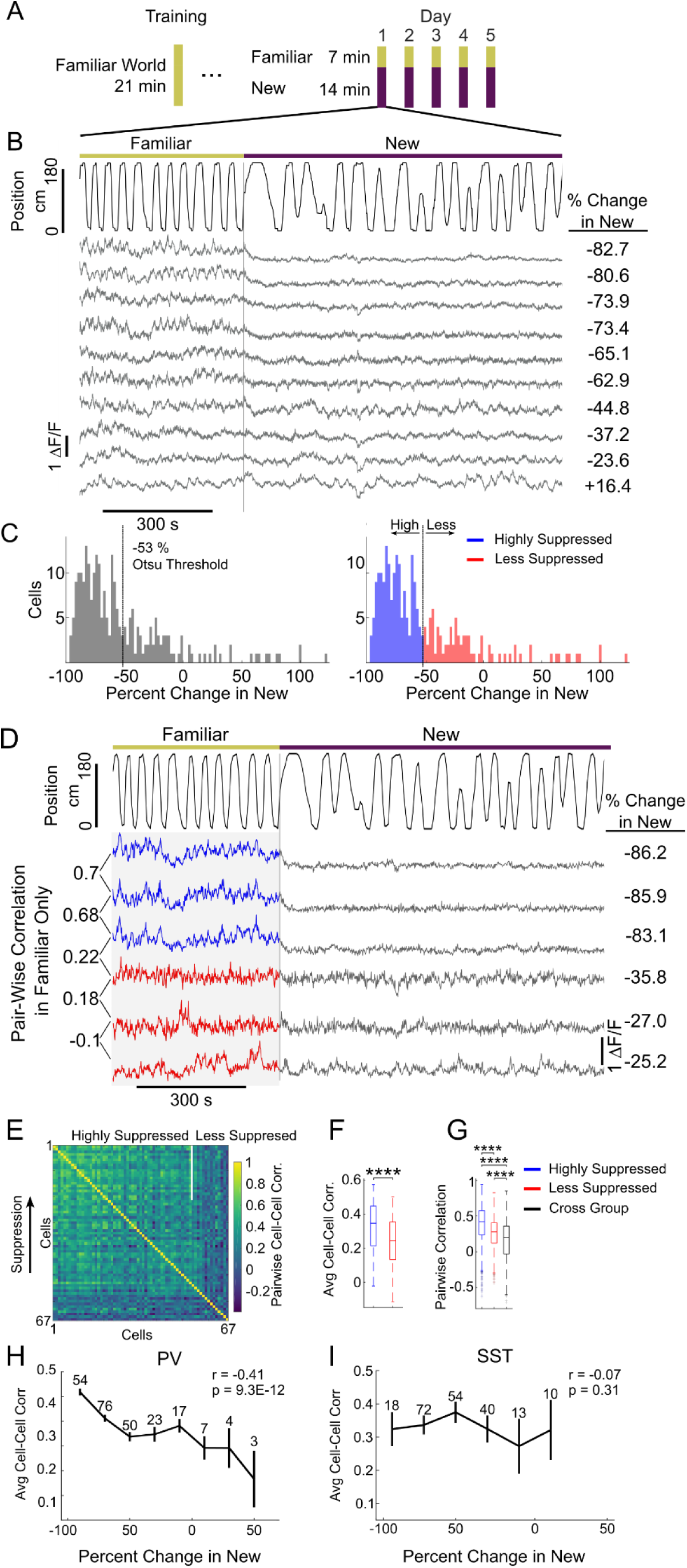
Suppression based subclass of PV-expressing interneurons shows higher correlation prior to new world exposure. **A**, Schematic of initial training and new world task. **B**, Example traces on first day exposure to new environment with mouse position at top and calcium activity from example cells in familiar and new environments. Percent change in activity for each cell from familiar to new (right). **C**, Histogram of measured percent change of all cells from 8 mice, split by Otsu threshold, and color coded by split (right). **D**, Example traces with pairwise cell-cell correlation in familiar only (left) and percent activity suppression (right). Traces are sorted from most suppressed to least suppressed. **E**, Example cell-cell correlation matrix for familiar traces in a single mouse sorted by most suppressed (top left) to least suppressed (bottom right). White vertical line marks separation between highly and less suppressed cells. **F**, Average cell-cell correlation shows a stronger correlation in highly suppressed cells (blue) than the less suppressed (red) (t-Test p = 2.4E-7.) **G**, Pairwise correlation of all cells within subgroups: all pairs within the highly suppressed (blue) cells, less suppressed (red), and high-less pairs (black). Highly suppressed pairs show strongest correlation, followed by less suppressed pairs which are still more correlated than high to less suppressed cell pairs (one way ANOVA p = 3.0E-280. Bonferoni-holm corrected t-test, high pairs to less pairs p=2.9E-69, high to cross pairs p = 1.8E-275, and less to cross pairs p = 3.1E-29). **H**, Average cell-cell correlation over percent change. PV cells show a strong relationship between cell-cell correlation and percent change (Pearson R = -0.41, p = 9.3E-12), while **I**, SST cells across show no relationship (R = -0.07, p = 0.31).

Our previous work using the same VR paradigm showed that exposure to a new environment decreased activity in both PV and somatostatin (SST)-expressing neurons. Here, again we saw that neuronal activity in PV^+^ neurons was decreased in the new environment in comparison to activity immediately preceding in the familiar (Fig. 1B). Closer inspection of activity from individual neurons indicated a range of activity change in the new environment, ranging from strongly suppressed to those with more activity in New. These responses were quantified by calculating the percent change in activity from familiar to new. Plotting these values for all cells combined across mice in a histogram showed a concentration of cells that were strongly suppressed with a long tail of less suppressed or even more activated neurons in New. Although the histogram did not show clear signs of subpopulations based on activity suppression, the concentration of strongly suppressed neurons suggested they may encompass a distinct population of neurons. To quantitatively split neurons into categories based on activity suppression in New, we used the Otsu method to define a threshold that divides neurons based on minimizing intraclass variance. Thus we separated neurons into two groups: highly suppressed cells with activity less than -53% in New relative to familiar and less suppressed cells with activity greater than -53%. Note that although we called the latter class “less suppressed”, in fact, this group also included cells that were activated in New. While these cells could comprise a third cluster, there were very few of them so we did not attempt to split them out (Fig. 1C).

Summed over all mice, 62.2% of cells were highly suppressed. This percentage in individual mice varied with many mice being similar to the mean but one mouse had very few less suppressed neurons and one mouse had no highly suppressed neurons (Fig. S1A1). We investigated possible explanations for results in these unusual mice. The mouse with few less suppressed neurons had relatively few neurons recorded (∼10-15 neurons compared to ∼30-60 neurons in other mice). Since less suppressed neurons are less common than highly suppressed neurons, this in combination with the few neurons recorded could account for the low number of less suppressed neurons as sampling variation.

The mouse with no highly suppressed neurons was more perplexing, since these are typically the majority of recorded cells. Since suppression of inhibitory activity is triggered by new environments and associated with creation of a new spatial map through remapping of place cells, we wondered if this process occurred in this mouse. We did not record pyramidal neurons in these experiments so we could not directly assess remapping. However, mice typically respond to new environments with a significant drop in performance that likely corresponds to the loss of the previous spatial map and creation of a new one. In theory, this does not have to happen since the dimensions of the track are exactly the same in the familiar and new environment. A mouse using purely egocentric cues to accomplish the task based on proprioception and optic flow could perform the task identically in a new environment by not attending to the change in spatial cues. In support of this theory, this mouse performed almost identically in the first exposure to the new environment in comparison to the preceding familiar epoch, in marked to contrast to the rest of the mice which performed considerably worse (Fig. S1B). Based on these data, we tentatively conclude that this mouse used primarily egocentric cues to accomplish the task and no remapping occurred in the new environment. Future simultaneous place cell recordings could answer this question, although very few mice show this type of behavior.

We further explored our approach to divide cells using the Otsu method. This approach is commonly used in image processing to split pixels into classes based on intensity value. In order to apply this method on percent change, we discretized suppression values into 5.5% bins, e.g. all values 90-84.5 were counted as one value, etc. Since the chosen bin width could affect the value of the threshold, we applied a range of bin widths and found an average threshold of -56.7±3.8% (Fig. S1C). For further analysis, we used our original threshold of -53%; however, most analyses of our subsequent analyses are robust to any value in this range.

Another possible explanation for high and less suppressed neurons was that the latter class was just noisy or poor quality cells so their fluorescence would not change much in New. Arguing against this, highly and less suppressed neurons had comparable signal-to-noise ratios (Fig. S1D). To further investigate the usefulness or applicability of a division between high and less suppressed, we tracked the suppression in New over the five days of repeated exposure. Interestingly, cells split into high and less suppressed on the first day of New, continued to be segregated across the five days, with highly suppressed continuing to be more suppressed than less suppressed neurons (Fig. S1E). This persistence suggested fundamental underlying differences between the two classes of neurons.

### Functional Connectivity within Suppression Groups

The division between highly and less suppressed neurons was defined using cell activity during the transition from familiar to New. To determine if this cell type classification extended into other functional characteristics, we examined dimensions that were orthogonal to the original splitting criterion. We focused on behavior in the initial familiar environment, before any exposure to the New environment. One characteristic that can occur within a defined cell type is high activity correlation during behavior, indicative of shared afferent inputs or synaptic coupling within the network. By ordering cells by suppression in New and examining activity in familiar only, an interesting pattern emerged (Fig. 1D). Cells with higher suppression values seemed to have higher activity correlation in familiar, even before being exposed to the new environment. To visualize all data from one mouse, we made a cell-cell correlation matrix, with cells ordered by suppression value. The resulting matrix shows clear organization with highly suppressed neurons having high cell-cell correlation with other highly suppressed neurons and lower correlation with less suppressed neurons (Fig. 1E, S1F). The average cell-cell correlation of highly suppressed neurons (using the average of all pairwise correlations) was significantly higher than less suppressed neurons (Fig. 1F, t-test, p = 2.4E-7). We also compared the value cell-cell correlations for cell pairs within the class or across classes (Fig. 1G). Again, the cell-cell correlations from highly suppressed pairs of neurons was larger than correlation within the less suppressed population (t-test, p = 2.9E-69, Bonferroni-Holm correction). Less suppressed neurons showed higher correlation within their population in comparison to cross pairs with highly suppressed neurons (t-test, p = 3.1E-29, Bonferroni-Holm correction).

To more easily visualize the relationship between cell-cell activity correlation in familiar and amount of suppression in New, we made a correlation plot between the two variables and collapsed individual cell data by binning cells by their percent change in new and averaging their correlation values. Here it was readily apparent that that cell-cell activity correlation is negatively correlated with percent change (Fig. 1H, Pearson Correlation, r = -0.41, p = 9.3E-12). This correlation is strongly driven by high activity correlation in highly suppressed neurons which flattens out in less suppressed neurons. There is a further decrease in correlation in the least suppressed neurons to the right of the x-axis, that are actually further activated in New. However, there are relatively few of these neurons making further investigation of their properties underpowered.

We examined possible artifactual explanations for this activity correlation. One candidate is a shared source of noise that introduces apparent activity correlation in fluorescence signal. One type of noise that is inherent to two-photon calcium imaging is neuropil signal that contaminates cellular regions of interest (ROIs) used to calculate dF/F. To test this possibility, we ran the same experimental and analysis protocols in somatostatin-expressing (SST) interneurons. While there was a similar range of activity suppression in New, there was no relationship to activity correlation in familiar (Fig. 1J, Pearson Correlation, r=-0.07, p = 0.31). Thus it is unlikely that a simple artifactual explanation is sufficient. Instead, we found that this connection between activity correlation and activity suppression in new environments was cell type-restricted, occurring in PV neurons but not SST.

We further examined the relationship between neuropil signal and activity correlation. Most calcium imaging software, including Suite2p which we used, removes neuropil signal by subtracting a scaled version of peri-ROI signal from ROIs fluorescence. However, there is no universally accepted value for this scaling and the subtracted signal itself is complex since neuropil signal is not necessarily independent of cell activity and, in fact, can be highly correlated. We varied the scaling factor of neuropil subtraction scaling to see when and if the relationship between cell-cell activity correlation and activity suppression in New was lost. We plotted the activity of a single highly suppressed neuron in Day 1 of the familiar to New experiment using different scaling factors to see how it affected the computed dF/F signal. Most values of scaling did not grossly affect activity dynamics (Fig. S1H). However at high scaling values, the activity of the cell flipped so positive-going peaks became negative-going. This occurs because the scaling of neuropil subtraction becomes too strong, flipping the actual signal. This also suggests that much of the neuropil signal is correlated with cell ROIs, probably reflecting signal coming from local dendrites. When we plotted cell-cell activity correlation in familiar against the binned percent change in New using these scaling factors, correlation persisted for all of the scaling factors, except those were the signal flipped (Fig. S1I), showing that subtracting increasingly larger fractions of neuropil signal did not affect this finding, until breaking the basic methodology of extracting activity signals. Finally we investigated an alternate approach to removing neuropil with the FISSA toolbox that uses blind-source separation and non-negative matrix separation to recover the original source signal from mixed source and neuropil signal (Keemink et al., 2018). Here we found similar results to our basic findings (Fig. S1I-K), again indicating that neuropil signal does not signficantly contribute to the high activity correlation seen in strongly suppressed neurons.

All these cell-cell activity correlation vs. cell suppression results are based only on activity correlation on Day 1 in familiar before any exposure to New. Next we examined how cell-cell activity correlation changed in both familiar and New across the five days of experiments. Does the cell-cell activity correlation seen in highly suppressed neurons in familiar persist or is it transient? Does that activity correlation also continue in the New environment and is it stable or transient? Across days in familiar, we found the same correlation was fairly stable suggesting that exposure to New did not significantly disrupt coding in familiar (Fig. 1L, top). In contrast, cell-cell activity correlation in highly suppressed neurons was strongly diminished in Day 1 (Fig. 1L, bottom). This result might be expected since activity in these neurons is strongly suppressed, however, it does show that any remaining activity does not show high levels of correlation and also that these cells don’t always show high activity correlation. Interestingly, over repeated days of exposure to New, the correlation structure re-emerged, becoming significant on day 2 and remaining significant over the remaining days. conclusion sentence conclusion paragraph.

### Suppression subclasses with locomotion

Activity in PV^+^ interneurons is strongly driven by locomotion (Arriaga and Han, 2017). We investigated the relationship between locomotion and activity in highly and less suppressed populations. One distinct possibility is that a locomotion signal preferentially targets highly suppressed neurons and this shared locomotion signal drives higher cell-cell activity correlation in this population. Another possibility is that the large drop of activity in highly suppressed neurons is due to decreased locomotion in New. However, neither of these possibilities are consistent with the data. There was no difference between high and less suppressed neurons in correlation of cell activity and locomotion (S2A, t-test p = 0.69), showing no preferential locomotion signal in highly suppressed neurons. There is also no decrease in locomotion in New, that might be responsible for decreased cell activity (Arriaga and Han, 2017).

We more thoroughly investigated the importance of locomotion to activity in our cells using a generalized linear model (GLM) to regress locomotion signals from activity traces. We included predictors based on speed and acceleration in both the physical and virtual world (S2B), and also searched for the optimal temporal offset between the modeled trace and actual trace. Then we subtracted the modeled locomotion-driven activity trace from the actual fluorescence signal to generate a relatively locomotion-independent activity signal. There was no difference in the correlation of the GLM fit to the original signal between highly and less suppressed neurons, suggesting similar quality of fit between the two groups (S2C). There was greater Root Mean Square Error (RMSE) between the GLM fit and activity signal in highly suppressed group (S2D, t-test p = 1.1E-10) and a larger temporal shift of the GLM fit as well (S2E, Wilcoxon rank-sum test p = 0.03), although the import of these differences are unclear.

As can be seen from the raw and subtracted signal, the locomotion GLM removes significant activity modulation from all cells, although significant non-locomotion-dependent activity remains (Fig. 2A). Using GLM subtracted signals, highly suppressed neurons still showed highly correlated activity in a correlation matrix from an example mouse (Fig, 2B). Highly suppressed neurons showed higher overall cell-cell activity correlation than less suppressed (Fig. 2C, t-test p = 4.3E-9). Highly and less suppressed pairs remained more correlated within each population than across populations (Fig. 2D, t-test p = 4.1E-27, Bonferroni-Holm correction). Finally binning cells by percent change in New, we saw a similar relationship in locomotion subtracted activity traces (Fig. 2E). Overall, these results show that the shared activity correlation seen in highly suppressed neurons in familiar environments is not driven by simple locomotion signals.

**Figure 2.**
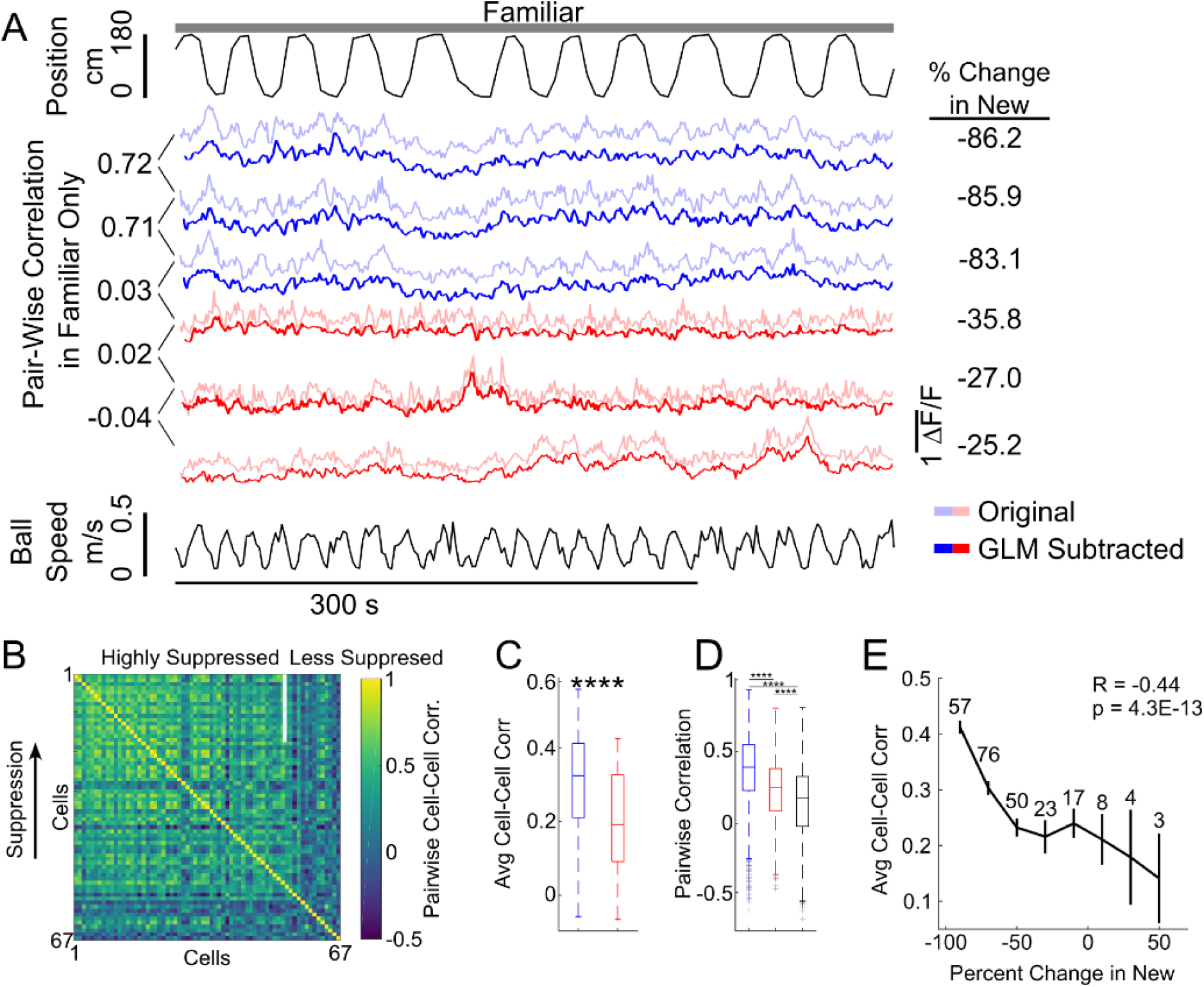
Cell-cell organization is not driven by locomotion signals. **A**, GLM regression subtracted activity traces (dark) and original traces (light) plotted with pairwise cell-cell correlation in familiar only between adjacent subtracted traces (left) and percent change of the cell (right). **B**, Example cell-cell correlation matrix for familiar GLM fit subtracted traces in a single mouse sorting by most suppressed (top left) to least suppressed (bottom right). White vertical line marks separation between highly and less suppressed cells. **C**, Average cell-cell correlation comparison shows a stronger correlation in the highly suppressed (blue) than the less suppressed (red) even after removing linear Locomotion fit (t-test p = 4.3E-9.) **D**, Pairwise correlation of all cells within subgroups: all pairs within the highly suppressed (blue) cells, less suppressed (red), and high-less pairs (black). Highly suppressed pairs maintain the strongest pairwise correlation followed by less suppressed pairs and then high-less pairs (one way ANOVA p= 2.0E-302. Bonferoni-holm corrected t-test, high pairs to Less pairs p = 1.3E-81, high to cross pairs p = 5.3E-295, and less to cross pairs p = 4.1E-27). **E**, Average cell-cell correlation over percent change for GLM fit subtracted traces show a strong negative relation (Pearson R=-0.44, p = 4.3E-13).

### Anatomical organization

Having established the existence of two groups of neurons based on functional criteria, we asked if there were anatomical differences between groups. First, we investigated whether our two groups of neurons corresponded with known subclasses of PV^+^ neurons based on cell layer distribution. The PV^+^ population can be divided into basket cells, bistratified cells, and a small population of axo-axonic cells. The cell layer distribution of these types differs, with basket cells and axoaxonic cells predominantly in the stratum pyramidale (SP) and bistratified in stratum oriens (SO). Therefore, we examined the somatic distribution of highly and less suppressed neurons to see if there were any layer preferences in the two groups. First, we examined the proportion of soma location by layer for the highly and less suppressed neurons and found a similar proportion in both, with the majority of neurons in SP and a minority in SO (Fig. 3A, paired t-test, p = 0.74). We quantified this as the SO:SP ratio which was not significantly different between the two neuron types (Fig. 3B). We also looked at the composition of somata in each cell layer by cell type which was also not significant (Fig. 3C, paired t-test, 0.74). We looked at characteristics of cell somata such as area and eccentricity and again found no significant differences (Fig. 3D, E, area t-test, p = 0.5, eccentricity, t-test, p = 0.72). Thus, we found no evidence for anatomical differences between highly and less suppressed neurons based on somatic characteristics, making it unlikely that these two classes of functionally defined neurons align with classically described PV^+^ subclasses. Instead, it is more likely that each functionally described group contains a distribution of classical subtypes. While our analyses rule out a categorical division, there may still be some moderate amount of subtype preference within each group which will require higher resolution experiments and analysis to determine.

**Figure 3.**
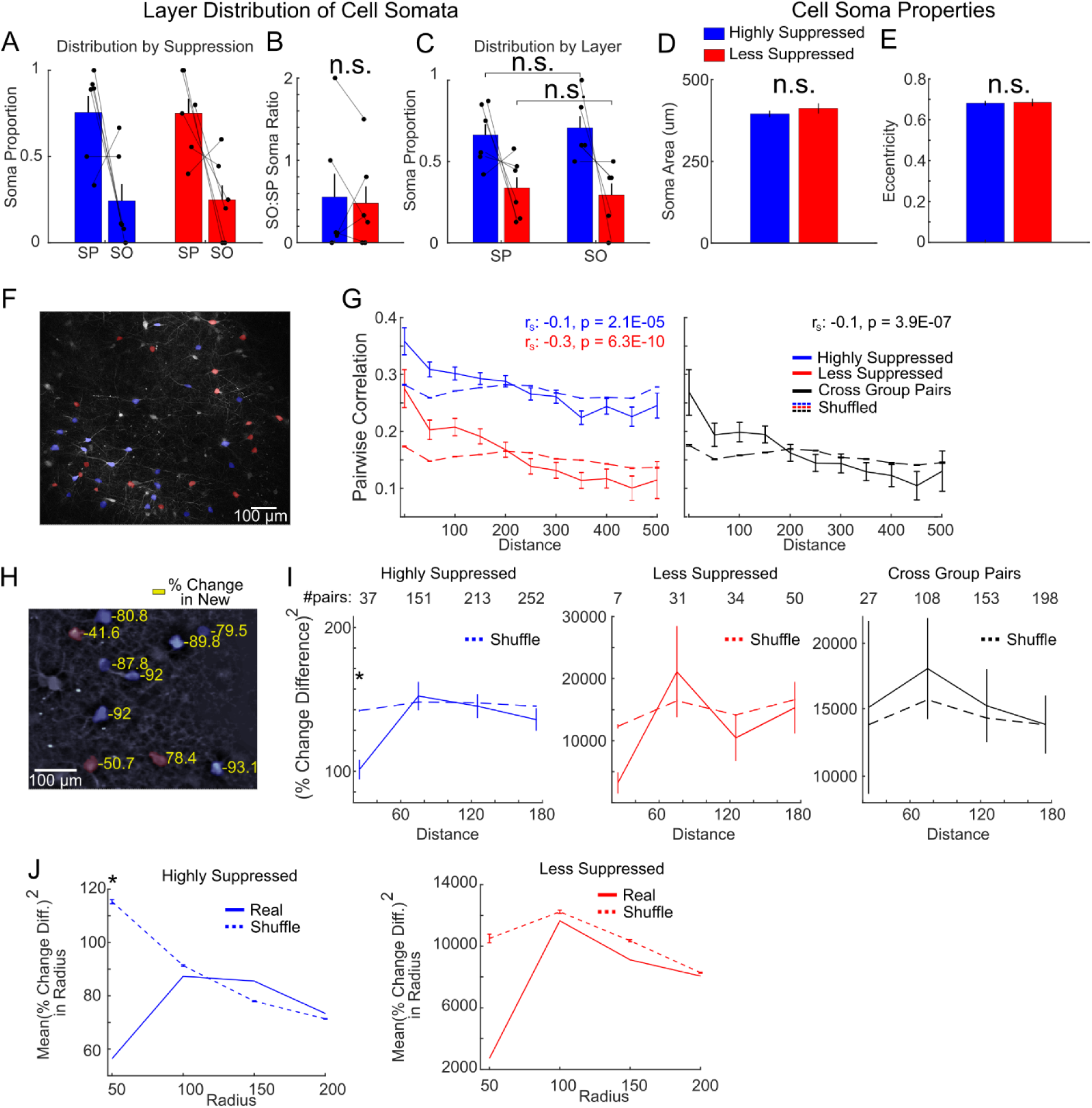
Highly suppressed cells are closer to other cells of similar suppression value. **A**, Distribution of suppression groups per mouse. Percentage of highly suppressed cells in stratum oriens vs stratum pyramidale (left) and percentage of less suppressed cells in stratum oriens vs stratum pyramidale (right). **B**, ratio of percentage in SO to SP from A showing no significant difference between groups (paired t-test, p=0.74). **C**, Percentage of cells in stratum pyramidale that are highly suppressed vs percentage in SP that are less suppressed (left), and percentage of cells in stratum oriens that are highly suppressed vs percentage in SO that are less suppressed. No significant difference between percentage of stratum pyramidale that are highly suppressed vs percentage of stratum oriens that are highly suppressed (paired t-test, p=0.74) or between percentage of SP that are less suppressed vs percentage of SO that are less suppressed (paired t-test, p=0.74). **D**, No significant difference between cell soma area (t-test, p=0.5), or **E**, cell soma eccentricity (t-test,p=0.72). **F**, Superimposed planes from one mouse. Highly suppressed cells (blue) and less suppressed cells (red) show pseudo-colored by group. **G**, Pairwise cell-cell correlation vs pairwise cell-cell distance. Cells of all groups show activity correlation drops at larger distances (Spearman correlation highly R = -0.1, p = 2.1E -5. Less R = -0.3, p = 6.3E-10. Cross R = -0.1, p – 3.9E-7). Also shown are shuffled pairs for each group as dotted errorbars. **H**, Example mean image with groups color coded and percent change value. **I**, Pairwise squared cell-cell percent difference over pairwise cell-cell distance for all pairs: highly suppressed only (left), less suppressed only (middle), and high-less cross pairs (right). Only highly suppressed pairs at a distance of 50 show lower than random difference (Bonferoni-holm corrected two-tailed test, p=0.04, n= 37 pairs). **J**, Average percent difference from all cells within radius distance for highly suppressed (top) and less suppressed (bottom). Only highly suppressed cells when compared to the average of other highly suppressed cells in a 50 micron radius show significantly lower difference than random (Bonferoni-holm corrected two-tailed test, p=0.04).

### Highly suppressed cells show high levels of activity correlation in familiar environments

Next, we investigated the spatial scale of activity correlation in different cell types. Consistent with our earlier work on PV and SST interneurons (Arriaga and Han, 2017), pairwise correlation decreased with increasing cell-cell distance in highly suppressed pairs, less suppressed pairs, and cross group pairs (Fig. 3F, G, Spearman correlation, highly suppressed pairs, r = −0.10, p = 2.1E-5, less suppressed pairs, r = −0.30, p = 6.3E-10), as well as for all pairs regardless of cell type (S3A). These results indicate cells closer together show higher activity similarity regardless of cell type, although highly suppressed neurons showed higher activity similarity within the group across distances.

We further explored this relationship within the highly suppressed neurons. If we further stratified highly suppressed neurons into sub-bands of suppression ranging from high to low, would they all behave similarly, or would differences appear? Surprisingly, we found that within the highly suppressed group, the most suppressed neurons (93%-63%) showed a relatively flat pairwise activity correlation across distance, while the least suppressed of the highly suppressed neurons (63%-53%) showed decreasing activity correlation with distance (S3B). This result suggests that the core of highly suppressed neurons show high activity similarity up to 500 μm in distance and highly synchronous activity is not strictly local. It also raises the possibility of distinct heterogeneity within the highly suppressed neurons that might be revealed with further experiments.

Next, we examined the relationship between percent suppression in New and distance between pairs of cells. We used the pairwise squared difference as a metric for similarity of magnitude of suppression and found that closely positioned highly suppressed cells had more similar levels of suppression than a shuffled distribution, while neither less suppressed or cross population pairs did (Fig. 3H, I, S3C; two-tailed test, p = 0.04, Bonferroni-Holm correction). This indicates that highly suppressed cells that are close to each other have a more similar level of suppression that expected by chance. We also looked at this relationship using a different organizing criteria. Instead of comparing pairs of cells, we focused on individual cells and calculated the percent change difference in suppression squared for all nearby cells within a certain radius. Again we found that for cells less than 50 μm, highly suppressed neurons had more similar suppression than expected by chance and this was not true for less suppressed (Fig. 3J).

These results suggest a highly local influence on magnitude of suppression in new environments, specifically acting on highly suppressed neurons. However, the small neighborhood we defined (≤ 50 μm) runs the risk of shared neuropil signal contamination contributing to similarity in signal between nearby cells. As a control, we examined less suppressed cells using similar methodology. If non-specific neuropil signal was responsible for similar suppression values in nearby cells, less suppressed neurons with nearby highly suppressed neighbors might be expected to show greater suppression, in comparison to less suppressed neurons without nearby highly suppressed cells. There was no such trend at close distances (S3D). As an additional test, instead of grouping by spatial radius and comparing suppression, we switched the selection criterion: we selected pairs of cells whose suppression values fell within a fixed percent-change window and examined their anatomical distances (Fig. S3E). Distances in these “similar suppression” pairs did not differ from shuffled controls, indicating that clusters of similarly suppressed cells are distributed throughout the imaged volume rather than forming small domains.

Finally, we tested whether cells showed any evidence of spatial clustering by suppression type. We calculated simple global measures of spatial intermixing between groups, including the sum of all cross-pair distances (Fig. S3F) and the minimum path between two same-group cells that passes through at least one cell of the opposite group (Fig. S3G). None of these measures differed significantly from shuffle, further indicating that highly and less suppressed cells are spatially intermingled rather than some form of segregation

Together, these anatomical analyses indicate that the functional split between highly and less suppressed PV^+^ neurons is unlikely to reflect the classical division of PV^+^ interneurons into basket, axo-axonic, and bistratified cells. Activity correlation declined with distance in all groups, but highly suppressed pairs remained more similar than other pairs across distances. Within the highly suppressed group, the most suppressed cells showed correlations that did not decline with distance up to about 500 µm, which suggests that their coordination is not strictly local. Highly suppressed cells that were close together (≤50 µm) also had more similar levels of suppression than expected by chance, whereas less suppressed and cross-group pairs did not, although this effect was modest. Finally, highly and less suppressed cells were spatially intermingled, with no evidence of clustering or segregation by type. Thus, the two PV^+^ groups are defined by their activity, not by anatomical location, and their coordination extends across the imaged volume rather than being confined to local domains.

### Spatial Coding properties of the highly and less suppressed

Previous studies have shown that interneurons exhibit location-modulated firing, potentially driven by feedback from CA1/CA3 place cells or feedforward inputs from medial entorhinal cortex grid cells (Czurkó et al., 2011; Ego-Stengel, 2007; Lee et al., 2014; Valero et al., 2015). We next tested whether high and less suppressed cells differed in any discernable coding properties, suggesting preferential routing of information or different computational roles in the two types of neurons. We started by examining spatial activity. To avoid behavioral variability, we restricted our analysis to long periods of running in the same direction (>150cm) and excluded the reward zone (first and last 10cm of the track). Since spatial activity in pyramidal neurons is direction-specific, we split our analysis in UP and DOWN direction runs (Fig. 4A). We also used a direction-specific metric of space, running from 0 -180 cm from the origin to end for UP and DOWN runs such that 180 cm is the far end of the track in UP runs and the near end in DOWN. To minimize the influence of speed and acceleration on calcium activity, we used the GLM-subtracted traces to generate spatial tuning curves for each cell. From these tuning curves, we calculated the center of mass (COM) to determine the spatial activity preferences for each cell (Fig. 4B; Fig. S4A, regular ΔF/F tuning curves prior to GLM-subtraction).

**Figure 4.**
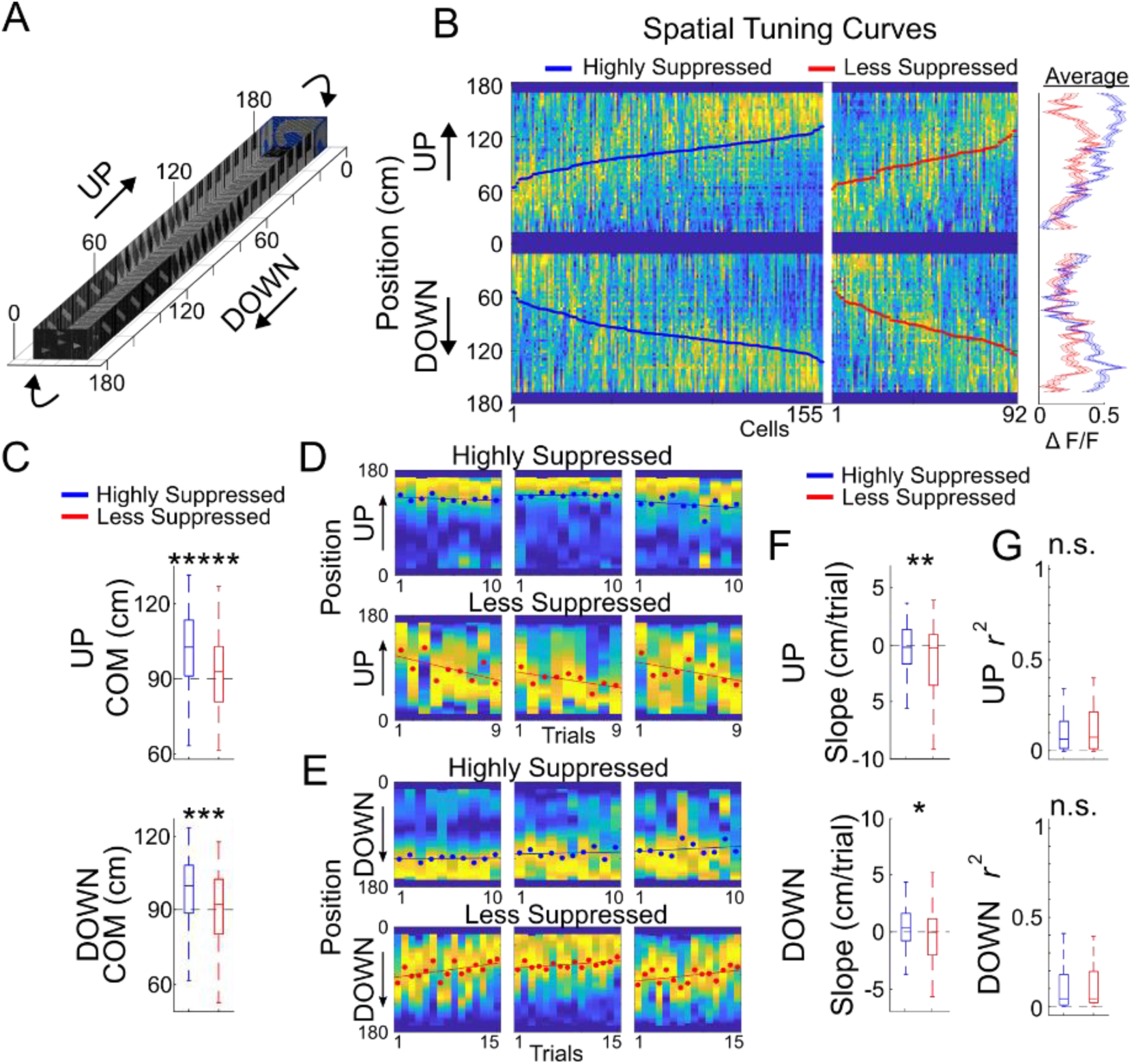
Highly suppressed neurons more active at far track end while less suppressed activity shifts backwards. **A**, Schematic of up and down traversal of the virtual track. Coordinates shown are relative to start = 0 and end = 180cm for each traversal so 180cm in the up direction is 0cm in the down direction. **B**, Spatial tuning curves of highly suppressed neurons shown activity closer to the far end of the track (left). All highly and less suppressed cells in both UP and DOWN trials split and sorted by center of mass separately. Spatially binned average dF/F per suppression group shown to the right. **C**, Highly suppressed cell activity center of mass (COMs) are significantly closer to the end, 180cm, on average in both the UP (top) and DOWN (bottom) trials (Wilcoxon rank-sum test, UP p=6.9E-6, DOWN p=9.8E-4). **D**, Spatial activity dynamics across runs. Example UP trial tuning curves for six different cells (3 highly, top row, and 3 less suppressed, bottom row) made per trial with overlaid COM per trial and linear fit of COMs across trials. **E**, Same as **D**, but with DOWN trials. **F**, Linear fit to COMs per trial show backwards shifting of activity, seen as significantly more negative slope in less suppressed neurons(t-test UP p=3.3E-3, DOWN p=0.03). **G**, Similar goodness of fit shown by no difference in linear fit (R squared) between the highly and less suppressed cells in either direction (Wilcoxon rank-sum test, UP p=0.13, DOWN p=0.67).

Highly suppressed PV interneuron population activity spanned the range of the track from the origin to the far end. However, this distribution was not uniform, instead there was robust bias for cells active near the far end of the track in both UP and DOWN runs, close to where rewards are given during successful behavior. In contrast, less suppressed cells showed more evenly distributed activity, with fewer neurons active near the far end of the track. Indeed, the COMs of highly suppressed neurons were significantly shifted toward positions beyond 90 cm in both the UP and DOWN directions, whereas less suppressed cells showed more centrally located COMs (Fig. 4C, Wilcoxon rank-sum test, UP p = 6.9E-6, DOWN p = 9.8E-4). Since average COM was closer to the far end in the highly suppressed group, we asked if COM location varied with amount of suppression within the group. Indeed we found significant correlation between COM and amount of suppression with more highly suppressed neurons having COMs closer to the far end of the track in both directions, while there was no correlation in the less suppressed neuron population (Fig. S4B, Pearson Correlation, UP r = -0.3, p = 1.3E-4, DOWN r = -0.18, p = 2.5E-2).

We noted that the tuning curves looked somewhat symmetric in the UP and DOWN directions, with cells active near the end of the track in UP also being active at the far end in DOWN runs. We first attempted to quantify this tendency by correlating the COMs for individual cells in the UP and DOWN directions, but this was not significant (Fig. S4C, Pearson Correlation, p = 0.5 for highly suppressed, p = 0.23 for less suppressed). However, their full tuning curves were strongly correlated after flipping the DOWN distance values, so they represent distance from start of the run, similar to UP (Fig. S4D, Pearson Correlation, highly suppressed: r = 0.52, p= 6.0 x 10^-12^, less suppresed: r = 0.26, p= 0.01). Together, these results suggest an important contributor to location of PV interneuron activity is distance from start in the track. We also examined possible differences in spatial information between high and less suppressed neurons but found no effect (Fig. S4E).

These results are based on activity in familiar on day 1 of the remapping protocol. Next we examined COM in familiar and New environments over the duration of the experiment. In Fam over five days of the recording protocol, highly suppressed neurons tended to fire towards the far end of the track in both UP and DOWN directions, while less suppressed were active earlier in the track. In the new environment, in the UP direction, spatial activity of high and less suppressed neurons was initially intermingled but highly suppressed neuron activity moved closer to the far end of the track, similar to the situation in Fam. Somewhat surprisingly, we found the opposite trend in the DOWN direction, where less suppressed neurons were active closer to the far end of the track than highly suppressed. While it would be very informative to know if the highly suppressed neurons were active closer to the end of the track reproducibly across different spatial environments, neuronal and behavioral activity did not stabilize over the five days of the protocol, so we did not attempt to quantify these differences. A longer duration of exposure to two environments, or a complete switch from one environment to another, rather than exposure to both the familiar and new in the same session, might produce cleaner results.

The mechanism for differential spatial firing remains unclear but we investigated one possible contributor. Backwards shifting of spatial firing across trials has been observed in place cells as well as a subset of interneurons (Ego-Stengel, 2007; Lee et al., 2004; Mehta et al., 2000; Roth et al., 2012). Preferential backwards shifting in less suppressed neurons could contribute to spatial activity closer to track start in comparison to highly suppressed neurons. To assess how tuning evolved within sessions, we examined COM dynamics on a trial-by-trial basis. For each cell, we fit a line to COM as a function of trial number and used the slope as a measure of systematic positional shift across trials (Fig. 4D-E). Less suppressed cells showed a significantly more negative slope than highly suppressed cells (Fig. 4F, t-test, UP p = 3.3E-3, DOWN p = 0.03), indicating a consistent backward shift in their preferred position over trials. In contrast, highly suppressed cells showed little systematic COM drift across trials. The goodness-of-fit (R²) of the linear models did not differ between groups (Fig. 4G, Wilcoxon rank-sum test, UP p=0.13, DOWN p=0.67), suggesting that differences in slope reflected genuine differences in systematic positional drift rather than differences in noise or model fit quality. This preferential backwards shifting we observed in FAM prior to exposure to NEW was not observed in either FAM or NEW over the duration of the protocol (Fig. S4G), again suggesting that disruption to the network from the remapping protocol destabilized typical dynamics that do not fully recover of the duration of experiments. However, in familiar before exposure to New, we clearly see evidence of selective backwards shifting in less suppressed neurons, identifying another functional coding property that separates these two PV populations.

### Classification and prediction of suppression classes

Next we tested if we could distinguish high and less suppressed neurons based solely on their anatomical and functional properties in familiar prior to new world exposure, without our previous splitting criterion based on activity in New. Such a result would further support the meaningful separation of these two populations using orthogonal selection criteria. We first used logistic regression to classify cells into highly suppressed versus less suppressed groups. As candidate predictors, we included all previously quantified features (anatomical location, COM position, spatial information, correlation measures, and trial-by-trial dynamics). To identify a compact and nonredundant feature set, we applied LASSO regularization, which identified 5 independent predictors including COM position and slope across trials, average cell-cell correlation, spatial information, and activity to speed correlation (Fig. 5A, S5A-B). Using these predictors, we fit a 10-fold cross-validated logistic regression model and assessed its performance. Model output is shown as the predicted probability (logit-transformed) of belonging to the highly suppressed class, with ground-truth labels overlaid to illustrate separation between classes (Fig. 5B). When organizing predicted probabilities as a function of suppression strength, we observed that most suppressed cells had the highest correct prediction confidence, while the opposite end of least suppressed was also high but lower and intermediate suppression cells showed the least predictive probability (Fig. 5B). Across mice with large numbers of recorded cells, the resulting confusion matrices were highly similar, whereas mice with fewer cells showed more variable confusion patterns, consistent with reduced statistical power in these animals (Fig. S5C).

**Figure 5.**
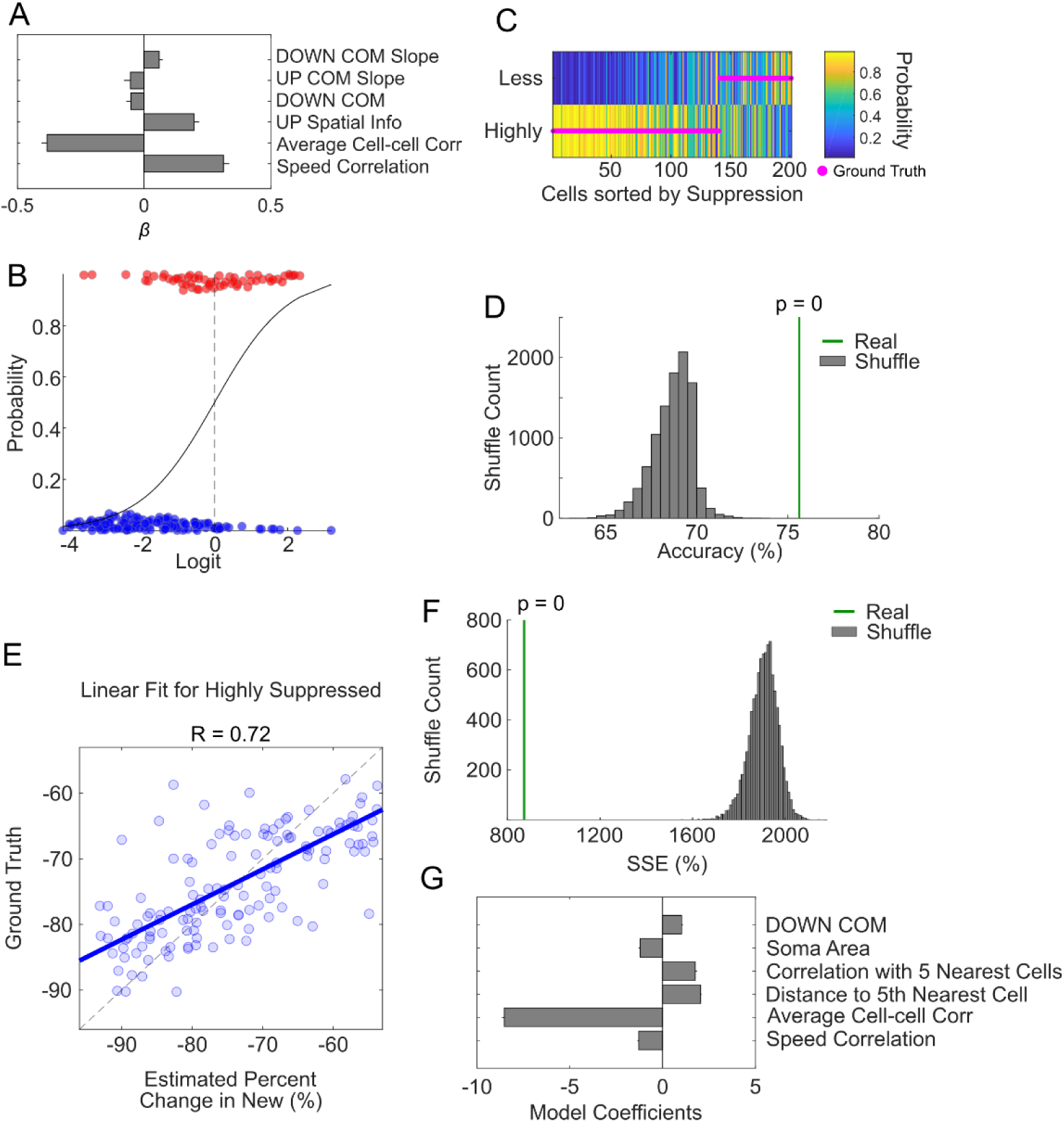
Neuronal functional properties are informative for suppression class and magnitude of suppression in highly suppressed neurons. **A**, Significant predictors in logistic model for determining suppression class. Average β for 10 fold cross validated logistic model predictors with s.e.m. per fold as error bars. **B**, Prediction of suppression class by logistic regression model. Estimated probability over logits of model with ground truth of individual cells. **C**, Estimated probability for individual cells with overlaid ground truth sorted by suppression. **D**, Accuracy of logistic regression compared to 10,000 shuffled suppression label models. (two-tailed test, p=0). **D**, Average β for 10 fold cross validated logistic model predictors with s.e.m. per fold as error bars. **E**, Suppression in highly suppressed cells is well-predicted by linear regression model. Ground truth vs linear regression estimated percent change in new. Linear fit of prediction to ground truth overlaid (R= 0.72). **F**, Sum of squared error from linear fit to ground truth compared to 10,000 shuffled suppression value models (two-tailed test, p=0).**G**, Significant predictors in linear regression model for determining magnitude of suppression in highly suppressed neurons. Average model coefficient for 10 fold cross validated linear model predictors with s.e.m. per fold as error bars.

To evaluate whether model performance was statistically significant, we shuffled the class labels 10,000 times and recomputed accuracy for each shuffle. The accuracy of the real model had no overlap with the shuffled distribution, indicating that the selected features reliably carry information about suppression class far above chance (Fig. 5D, two-tailed test, p = 0).

We next asked whether suppression could be predicted as a continuous variable. We trained a linear regression model to predict each cell’s percent change value from the same feature set. Across all cells, the model performed poorly (Fig. S5D). Interestingly, fitting the model solely to the less suppressed population showed a similarly poor fit, suggesting the poor fit to the entire population of PV cells could be driven by a weak relationship between predictors and suppression value in in the least suppressed group (Fig. S5E). We therefore restricted the analysis to highly suppressed cells only and refit the linear model. In this subset, predicted suppression values showed a good linear relationship with ground-truth percent change, indicating that suppression strength within the highly suppressed group is systematically related to the measured features (Fig. 5E). We also examined the linear model’s prediction error in individual mice, finding a similar trend to the logistic model where mice with fewer cells showed a higher average error (Fig S5F, one way ANOVA p =5.8E-144).

LASSO regularization for the linear model identified a set of predictors, some of which were shared with the logistic regression model such as average cell-cell correlation and speed correlation, but others that were specific contributors to this model such as distance to 5th nearest neighbor cell and activity correlation with five nearest neighbors (Fig 5G,S5G, H). We examined the activity relationship between highly suppressed neurons and nearby neighbors because of our earlier finding of higher activity correlation with nearby higher suppressed neurons within 50 μm (Fig. 3I, J), suggesting activity coordination within a local neighborhood of neurons. This finding of predictors unique to highly suppressed neurons is consistent with our earlier observations that highly suppressed cells show additional anatomical and functional organization within the group that is not shared with less suppressed cells. As before, we assessed significance by shuffling the suppression values 10,000 times and recomputing model error. Again the real model had no overlap with the shuffled distribution, confirming that the relationship between features and suppression strength in highly suppressed cells is far above chance (Fig 5F, two-tailed test, p=0).

These data demonstrate that within the highly suppressed group, the amount of suppression in New was predictable, having a roughly linear relationship with several predictors. Together this result and our finding that cells could be classified into high and less suppressed groups with other predictors reinforce the importance of several factors to the identity and function of these groups, including cell-cell activity correlation, spatial preference of activity, and backwards shifting of activity.

## Discussion

Our results reveal structured functional heterogeneity within CA1 PV^+^ interneurons in new spatial environments, indicating an underlying circuit structure. Neurons could be split into high and less suppressed groups in the new environment that were already distinguishable in the familiar environment by within-group activity correlation and spatial coding properties and dynamics. In contrast, these groups were not separable by gross anatomical features suggesting they did not correspond to classically defined PV^+^ subclasses. Together, these findings indicate that novelty-related suppression reflects pre-existing functional organization within the PV^+^ population and identifies a coordinated highly suppressed subnetwork embedded within a broader heterogeneous inhibitory network.

These findings reveal hidden complexity within novelty-related disinhibition. Reductions in inhibitory tone have been proposed to facilitate learning by increasing pyramidal neuron excitability, resulting in downstream synaptic plasticity and information encoding (Donato et al., 2013; Karunakaran et al., 2016; Khan et al., 2018; Letzkus et al., 2015). In the hippocampus, new environments are accompanied by remapping of spatial representations with enhanced network flexibility, in part to allow context-specific learning. Our data are broadly consistent with this model, but indicate that disinhibition is selective rather than global, targeting a specific subnetwork. This organization supports a model in which novelty selectively relaxes inhibition in part of the circuit to permit plasticity and learning, while preserving enough inhibitory function in the remaining PV population to sustain some subset of ongoing dynamics and computations. This heterogeneous circuit organization addresses the plasticity-stability tradeoff by utilizing distinct specialized circuits for plasticity or stability.

The strongest evidence for functional organization within cell classes identified by novelty response comes from the highly suppressed cells, which exhibited higher within-group correlation even before mice were exposed to the new environment. Since this activity correlation measurement came from the familiar environment only, this measurement was orthogonal to our original sorting criterion, supporting the biological validity of this division. Because the high activity correlation has important implications for network information processing and can be prone to artifact, we went to significant pains to validate this finding. This correlation persisted after regressing out locomotion-related signals and after multiple controls for neuropil contamination, including an alternate neuropil subtraction pipeline (Keemink et al., 2018), making simple behavioral or imaging explanations unlikely. Moreover, a similar correlation structure was not observed in SST^+^ interneurons using the same experimental protocol and analysis framework, indicating specificity to PV^+^ interneurons and arguing against a generic calcium imaging artifact. Thus we interpret the highly suppressed cell as forming a functional subnetwork, shown by stronger internal coordination within the broader PV^+^ pool network.

How this coordinated activity arises remains unresolved, but there are several possible non-exclusive mechanisms. Stronger within-group correlation could reflect shared afferent drive from either long distance or local connections, common neuromodulatory control, or electrical coupling through gap junctions. Electrical coupling is particularly attractive in the case of PV^+^ interneurons, because gap junctions between fast-spiking interneurons are well established, contribute to synchrony and hippocampal oscillations, and are critical for short-term memory (Allen et al., 2011; Gulyás et al., 2010; Holzbecher and Kempter, 2018; Traub et al., 2001). Gap junctions are thought to connect nearby cells which could contribute to the higher correlation seen in cells less than 50 μm apart. Common synaptic input from shared presynaptic neurons is also a candidate mechanism at these short distances. Both of these mechanisms suggest that local circuit organization contributes to this structure. At the same time, highly and less suppressed cells were spatially intermingled overall, arguing against a simple model in which the two groups occupy segregated anatomical domains. Instead there appears to be local microstructure embedded within a spatially intermixed PV population.

While there was greater activity correlation at short distances, there was also spatially broad correlation across high suppressed cells, with many pairs showing little loss across 500 μm. Here, shared synaptic input or common neuromodulatory regulation are likely to contribute to this longer range activity correlation. In both the hippocampus and cortex, inhibitory interneurons can be selectively targeted by feedforward long-range inputs and feedback local pyramidal neuron ensembles. Either mechanism requires heterogeneity in PV^+^ neurons. Recent work has identified significant specialization in neuronal populations, even those previously believed to be homogeneous. CA1 pyramidal cells differ by birthdate, with resulting differences in sublayer distribution, gene expression, and function (Danielson et al., 2016; Deguchi et al., 2011; Fernández-Ruiz et al., 2017; Huszár et al., 2022; Mizuseki et al., 2011; Valero et al., 2015; Xu et al., 2014). Functional differences by birthdate are also seen in interneurons with early- and late-born PV basket cells differentially regulated by experience and learning (Donato et al., 2015). Interneurons can connect to pyramidal neurons with surprising specificity, including PV^+^ basket cells that receive more inputs from superficial hippocampal pyramidal neurons (Favuzzi et al., 2019; Fernández-Ruiz et al., 2017; Harvey et al., 2023; Lee et al., 2014; Valero et al., 2015), while preferentially targeting deep pyramidal neurons. It is unknown if the highly suppressed neurons target a specific subset of pyramidal neurons; however, postsynaptic pyramidal neurons will receive lower inhibition in a new environment which should favor plasticity in these neurons. This proposed functional split in pyramidal neurons with distinct ensembles showing plasticity and stability has been seen in study that obscured the clarity of a familiar virtual environment with visual fog (Shin et al., 2022). One subset of pyramidal neurons retained the existing place map while another population remapped. Thus pyramidal neurons can also split into stable and dynamic populations, corresponding to the highly and less suppressed PV^+^ neurons described here.

A particularly attractive hypothesis for the origin of functional interneuron specialization is some form of genetic specification. Recent work in the posterior parietal cortex identified a subnetwork of SST^+^ neurons that is labeled by specific enhancer, with resulting differences in gene expression (Green et al., 2023). This subnetwork showed high activity correlation during behavior, driven by gap junctional coupling. Functionally these neurons carried an error correction signal that was critical for goal-directed navigation. The increasing identification of neuronal enhancer elements holds promise for effectively targeting subsets of broader interneuron populations (Ben-Simon et al., 2022; Furlanis et al., 2025)

Finally we observed differences in activity properties with highly suppressed neurons being more active toward the end of the track and less suppressed neurons having activity that shifted backwards in the familiar environment. While the functional role of these observations are unclear, the activity towards the end of the track has an interesting and important correlate. In this behavioral task, mice are rewarded at the far end of the track, suggesting a link between activity and upcoming rewards in highly suppressed neurons. Interestingly, in addition to place activity, hippocampal pyramidal neurons can also be “reward” cells, with activity set at some fixed distance to reward, with many having activity close to rewards (Gauthier and Tank, 2018; Sosa et al., 2025). Recent work from our lab showed that place and reward cells are largely separate populations within one behavioral session (Dhanerawala et al., 2026). This finding in pyramidal neurons complements results shown here of distinct PV^+^ interneuron classes, one with activity close to rewards. End of track activity in highly suppressed neurons could be driven by feedback reward cell activity or through shared feedforward inputs. Another mechanism that could contribute to end of track activity is neuromodulation through dopamine. Another study from our lab used two-photon imaging and optical sensors to measure dopamine release during a goal-directed operant task (Molina et al., 2026). We found distinct spatio-temporal domains of dopamine release. One domain corresponding to the stratum pyramidale and apical dendrite showed a ramping increase in dopamine as mice approached the reward zone. Cellular excitation through the D1 excitatory receptor which is expressed in some hippocampal interneurons (Gangarossa et al., 2012; Puighermanal et al., 2017), could contribute to the end of track activity seen in highly suppressed PV^+^ neurons.

Here, we consider several limitations of the study. First, we used the Otsu threshold to split PV neurons into two classes. While there were meaningful distinctions between cells divided this way and our findings were robust across a range of thresholds, it remains unclear if the underlying biological distribution is discrete or continuous. Second, our anatomical analysis was restricted to soma location and easily observable soma properties. Higher resolution analysis of axonal targets or gene expression would be illuminating, although such approaches would introduce significantly greater experimental complexity by requiring correlative mapping between functionally defined cells *in vivo* and *post hoc* anatomy or gene expression analysis. Third, we did not simultaneously record pyramidal neurons, which would provide useful information about coordination of PV interneurons with functionally defined ensembles of pyramidal neurons. Finally, we could only record from a limited and variable number of neurons from each animal which introduced stochasticity into our results and limited statistical power.

In summary, our results identify a coordinated, highly suppressed PV^+^ subgroup that is selectively modulated during novelty. This subnetwork, in combination with the remaining PV^+^ neurons that are relatively less affected, provide the hippocampal network with both stable and suppressed inhibition that may help balance plasticity with stability. Rather than acting on the PV^+^ population as a whole, novelty appears to engage structured functional diversity within inhibition. More broadly, these findings suggest that experience-dependent circuit reconfiguration may operate through selectively organized inhibitory subnetworks within canonical cell classes, a principle that may extend beyond the hippocampus to cortical circuits (Favuzzi et al., 2019; Green et al., 2023; Khan et al., 2018; Ko et al., 2011).

## Acknowledgements

We thank Pan Ye Li, Jinkyung Kim, Mark Presker, and members of the Han lab for comments and discussion.

Funding was provided by the National Institute of Mental Health (5R01MH123517) (E.B.H.), the Cognitive, Computational, Systems Neuroscience Pathway at Washington University in St. Louis (M.A.), and the McDonnell Institutes for Systems and Cellular/Molecular Neuroscience (E.B.H.)

## Supplemental Figures

**Figure S1.**
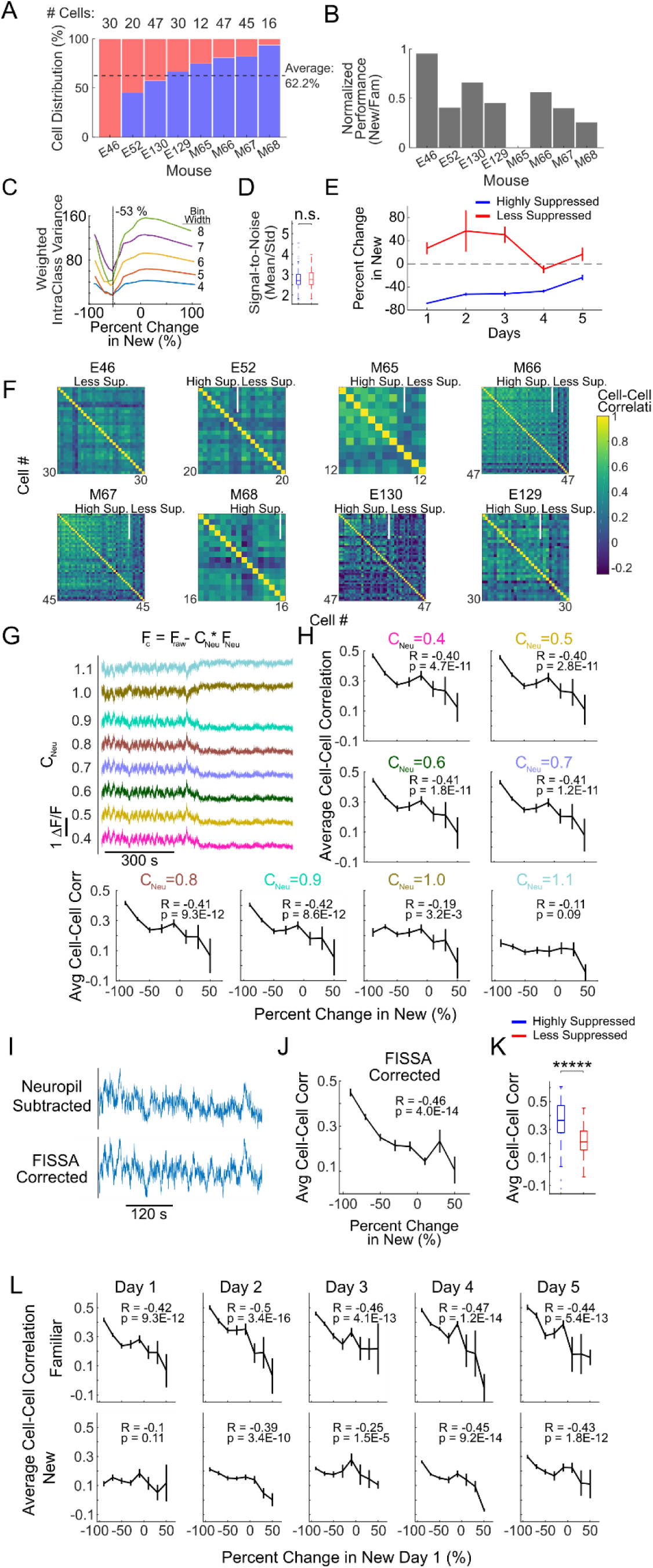
Percent change categories and cell-cell correlation relationship are robust to noise. **A**, Distribution of cells that are highly suppressed or less suppressed per mouse. **B**, Normalized performance (rewards per minute in new over rewards per minute in familiar) per mouse. **C**, Weighted intraclass variance calculated using various suppression bin sizes. Average Otsu threshold (minimum) for all bins is -56.7± 3.8. Original Otsu threshold from 5.5% bin overlaid. **D**, No significant difference in signal to noise ratio (mean over standard deviation fluorescence in familiar, t-test p=0.42). **E**, Average suppression value of highly and less suppressed cell groups over five days of exposure. error bars represent s.e.m. **F**, All mice cell-cell correlation matrices sorted by suppression. White line indicates the split between highly and less suppressed cells. **G**, Example cell fluorescence when using different constant values to subtract and correct for neuropil signal. Note that at high neuropil constant values, subtracted trace flips indicating that neuropil constant is too high resulting in signal inversion. **H**, Higher activity correlation for highly suppressed cells is maintained across wide range of neuropil values. Relationship is only lost at high fluorescent inverting values. **I**, Example cell fluorescence with alternative method to isolate signal from neuropil using FISSA toolbox. **J**, Resulting relationship between original percent change values and cell-cell correlation calculated on FISSA corrected fluorescence. **K**, FISSA corrected average cell-cell correlation remains stronger in highly suppressed cells (t-test p=1.4E-15). **L**, High activity correlation in highly suppressed cells is maintained in familiar across five days of exposure to New. In the new environment, this relationship is initially lost but re-emerges over continued exposure to New.

**Figure S2.**
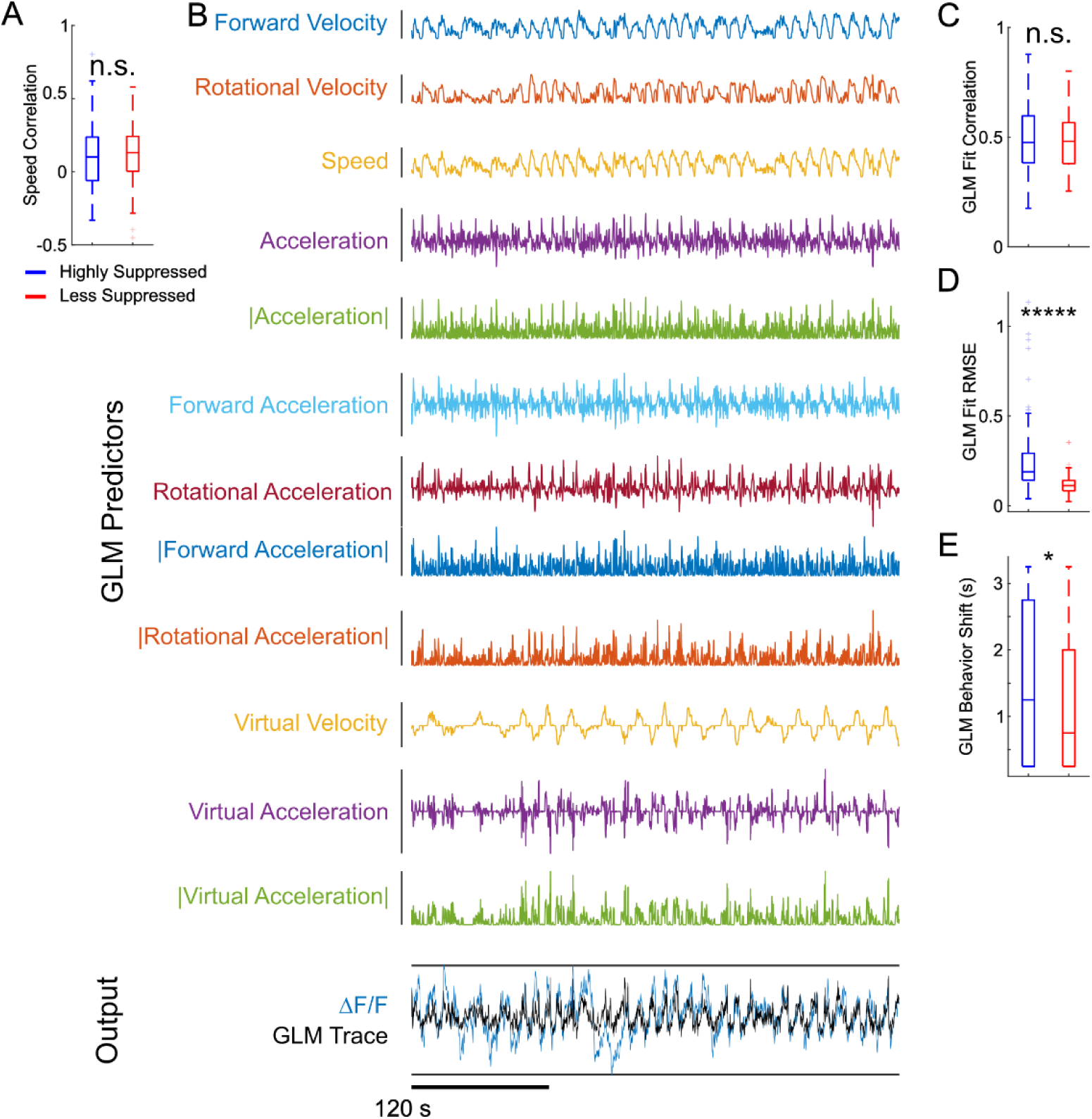
Distinct generalized linear model fits between highly and less suppressed. **A**, No significant difference in speed correlation between highly and less suppressed cells (t-test p=0.69). **B**, Example traces of all behavioral inputs into the GLM model and with resulting fitted trace underneath. **C,** No significant difference in model fit correlation between highly and less suppressed cells (t-test p= 0.86). **D,** Significantly larger root mean squared error in highly suppressed GLM fits (t-test p=1.1E-10). **E**, Significantly more forward shift to behavior to fit highly suppressed cells (Wilcoxon rank-sum, p=0.03).

**Figure S3.**
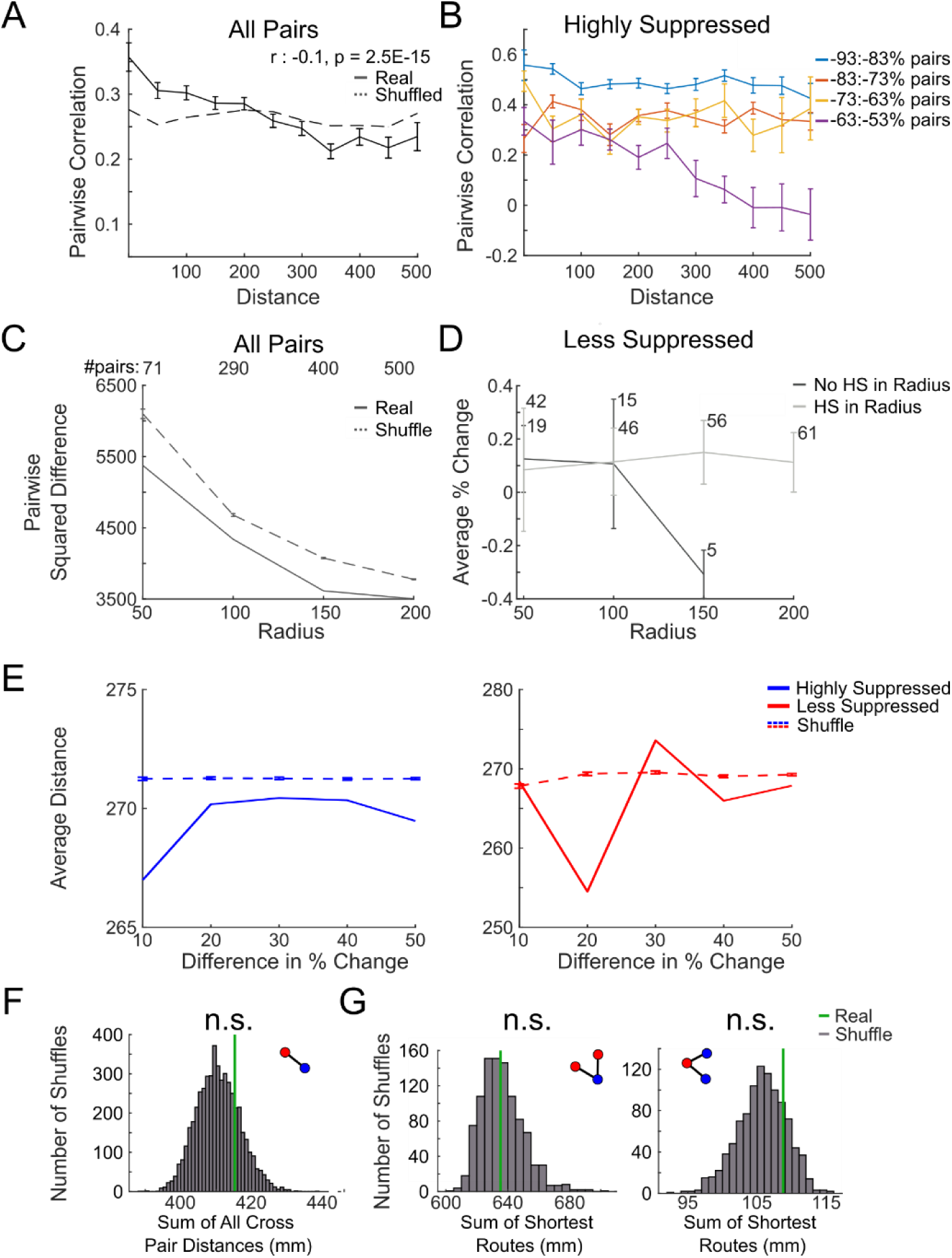
No anatomical organization across cell suppression classes. **A**, All cells regardless of suppression show a negative cell-cell correlation to cell-cell distance relationship (Spearman Correlation, r=-0.1, p=2.5E-15). **B**, Highly suppressed cell-cell pairwise correlation vs cell-cell distance split into pairs of similar suppression show the most suppressed cells remain correlated across long distances. Only the least suppressed of the highly suppressed cells show loss of activity correlation across longer distances. **C**, Pairwise squared cell-cell percent difference over pairwise cell-cell distance for all pairs combined shows no significant difference from shuffled pairs. **D**, Less suppressed cells split into cells that have highly suppressed cells in proximity of varying radius vs those that don’t. Presence of highly suppressed cells do not impact percent change values through light contamination (t-test 50μm radius p=0.87, 100μm radius p=0.98). **E**, Average distance of cells of similar suppression values are not significantly closer than shuffled cells for either the highly suppressed (left) or the less suppressed (right). **F**, Sum of all cross pairs is not significantly larger than shuffled cell distributions showing no separation between groups (two-tailed test p=0.45). **G**, Sum of smallest paths between to same category cells (less suppressed left, highly suppressed right) that pass through at least one opposite category cell is not significantly farther than shuffled (two-tailed test, less suppressed p=0.93, highly suppressed p=0.38) shows infiltration between both groups.

**Figure S4.**
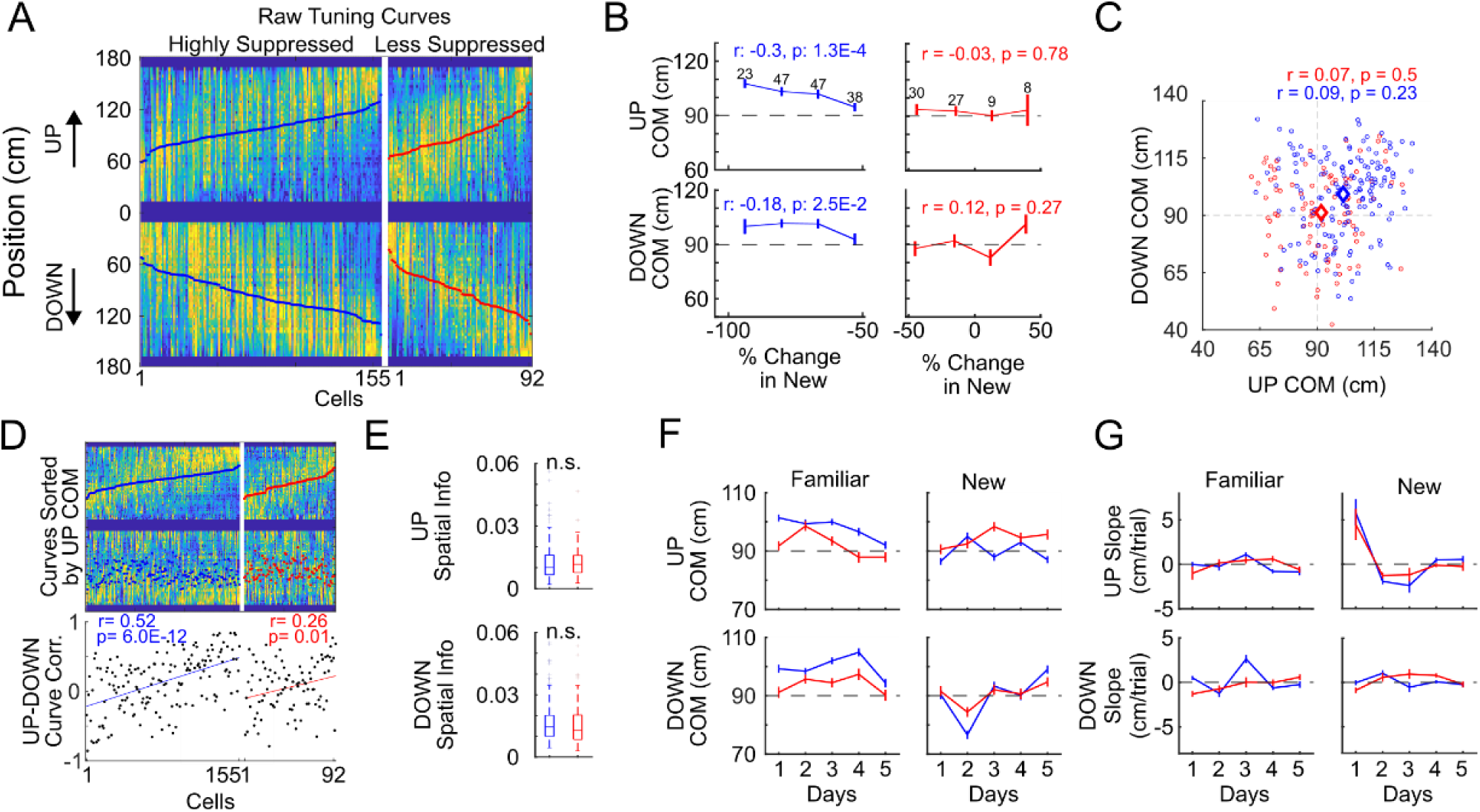
Spatial coding and activity dynamics across trials. A, Tuning curves using non GLM subtracted traces show similar function with slightly broader fluorescence. **B,** Center of mass in both UP and DOWN directions show strong relationship with percent change value exclusively for the highly suppressed (Pearson correlation, highly suppressed UP r=-0.3, p = 1.3E-4, highly suppressed DOWN r=-0.18, p= 2.5E-2, less suppressed UP r=-0.03, p= 0.78, less suppressed DOWN r=0.12, p= 0.27). **C**, No significant correlation between UP COM and DOWN COM in either population (highly suppressed R=0.09, p= 0.23, less suppressed R=0.07, p= 0.50). **D**, UP tuning curves are more correlated to DOWN tuning curves with cells whose COM is closer to the end of the track for both cell classes (Pearson correlation, highly suppressed r = 0.52, p = 6.0E-12, less suppressed r = 0.26, p = 0.01). **E**, No significant difference in spatial information provided by either highly suppressed or less suppressed in either the UP (top) or DOWN (bottom) direction (t-test UP p = 0.29, DOWN p = 0.27). **F**, Average COM per group in both familiar and new over all 5 days in UP (top row) and DOWN (bottom row). **G,** Average Slope per group in both familiar and new over five days in UP (top row) and DOWN (bottom row).

**Figure S5.**
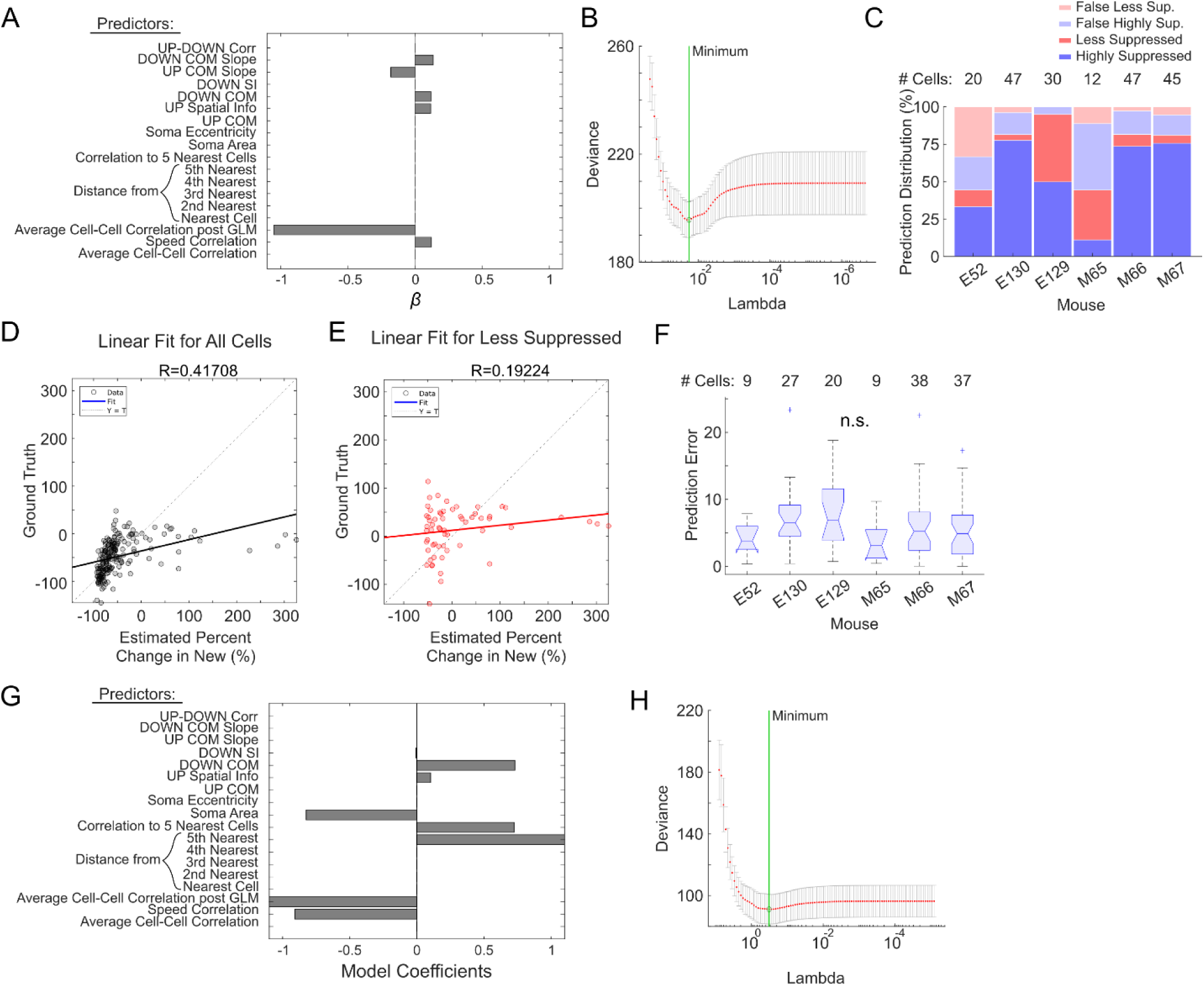
LASSO regularization removes most redundant or non-informative predictors from models. A, β for minimum deviance logistic model where all other predictors have been set to 0. **B**, Deviance over λ for logistic regression model showing minimum deviance λ=2.4E-2. **C**, Confusion matrix per mouse of final minimum predictor model. **D**, Linear model estimation of prediction is poor for all cells and E, less suppressed cells. **F**, Prediction error by mouse and number of cells. **G**, Model Coefficients for minimum deviance highly suppressed percent change linear model where all other predictors have been set to 0. **H**, Deviance over λ for highly suppressed percent change linear regression model showing minimum deviance λ=3.7E-2.

## Bibliography

Allen K, Fuchs EC, Jaschonek H, Bannerman DM, Monyer H. 2011. Gap Junctions between Interneurons Are Required for Normal Spatial Coding in the Hippocampus and Short-Term Spatial Memory. The Journal of Neuroscience 31:6542–6552. DOI: 10.1523/jneurosci.6512-10.2011

Arriaga M, Han EB. 2019. Structured inhibitory activity dynamics in new virtual environments. eLife 8:e47611. DOI: 10.7554/eLife.47611

Arriaga M, Han EB. 2017. Dedicated Hippocampal Inhibitory Networks for Locomotion and Immobility. The Journal of Neuroscience 37:9222.

Ben-Simon Y, Kaefer K, Velicky P, Csicsvari J, Danzl JG, Jonas P. 2022. A direct excitatory projection from entorhinal layer 6b neurons to the hippocampus contributes to spatial coding and memory. Nature Communications 13:4826. DOI: 10.1038/s41467-022-32559-8

Czurkó A, Huxter J, Li Y, Hangya B, Muller RU. 2011. Theta Phase Classification of Interneurons in the Hippocampal Formation of Freely Moving Rats. The Journal of Neuroscience 31:2938–2947. DOI: 10.1523/jneurosci.5037-10.2011

Danielson NB, Zaremba JD, Kaifosh P, Bowler J, Ladow M, Losonczy A. 2016. Sublayer-Specific Coding Dynamics during Spatial Navigation and Learning in Hippocampal Area CA1. Neuron 91:652–665. DOI: 10.1016/j.neuron.2016.06.020

Deguchi Y, Donato F, Galimberti I, Cabuy E, Caroni P. 2011. Temporally matched subpopulations of selectively interconnected principal neurons in the hippocampus. Nat Neurosci 14:495–504. DOI: http://www.nature.com/neuro/journal/v14/n4/abs/nn.2768.html#supplementary-information

Dhanerawala Z, Jiang B, Molina G, Bano E, Pacozzi L, Wang H, Han EB. 2026. VIP+ interneuron control of the hippocampal cognitive map. Current Biology. DOI: 10.1016/j.cub.2026.07.050

Donato F, Chowdhury A, Lahr M, Caroni P. 2015. Early- and Late-Born Parvalbumin Basket Cell Subpopulations Exhibiting Distinct Regulation and Roles in Learning. Neuron 85:770– 786. DOI: 10.1016/j.neuron.2015.01.011

Donato F, Rompani SB, Caroni P. 2013. Parvalbumin-expressing basket-cell network plasticity induced by experience regulates adult learning. Nature 504:272–276. DOI: https://doi.org/10.1038/nature12866%20http://www.nature.com/nature/journal/v504/n7479/abs/nature12866.html%23supplementary-information

Dupret D, O’Neill J, Csicsvari J. 2013. Dynamic Reconfiguration of Hippocampal Interneuron Circuits during Spatial Learning. Neuron 78:166–180. DOI: 10.1016/j.neuron.2013.01.033

Ego-Stengel VMAW. 2007. Spatial selectivity and theta phase precession in CA1 interneurons. Hippocampus 17:161–174.

Favuzzi E, Deogracias R, Marques-Smith A, Maeso P, Jezequel J, Exposito-Alonso D, Balia M, Kroon T, Hinojosa AJ, F. Maraver E, Rico B. 2019. Distinct molecular programs regulate synapse specificity in cortical inhibitory circuits. Science 363:413–417. DOI: 10.1126/science.aau8977

Fernández-Ruiz A, Oliva A, Nagy GA, Maurer AP, Berényi A, Buzsáki G. 2017. Entorhinal-CA3 Dual-Input Control of Spike Timing in the Hippocampus by Theta-Gamma Coupling. Neuron 93:1213–1226.e5. DOI: 10.1016/j.neuron.2017.02.017

Forro T, Klausberger T. 2023. Differential behavior-related activity of distinct hippocampal interneuron types during odor-associated spatial navigation. Neuron S089662732300380X. DOI: 10.1016/j.neuron.2023.05.007

Furlanis E, Dai M, Leyva Garcia B, Tran T, Vergara J, Pereira A, Gorissen BL, Wills S, Vlachos A, Hairston A, Dwivedi D, Du S, McMahon J, Huang S, Morabito A, Vazquez A, Kim S, Lee AT, Chang EF, Razzaq T, Qazi A, Vargish G, Yuan X, Caccavano A, Hunt S, Chittajallu R, McLean N, Hewitt L, Paranzino E, Rice H, Cummins AC, Plotnikova A, Mohanty A, Tangen AC, Shin JH, Azadi R, Eldridge MAG, Alvarez VA, Averbeck BB, Alyahyay M, Vallejo TR, Soheib M, Vattino LG, MacGregor CP, Chatain CP, Banks E, Olah VJ, Naskar S, Hill S, Liebergall S, Badiani R, Hyde L, Hanley E, Xu Q, Allaway KC, Goldberg EM, Rowan MJM, Nowakowski TJ, Lee S, Favuzzi E, Kaeser PS, Sjulson L, Batista-Brito R, Takesian AE, Ibrahim LA, Iqbal A, Pelkey KA, McBain CJ, Dimidschstein J, Fishell G, Wang Y. 2025. An enhancer-AAV toolbox to target and manipulate distinct interneuron subtypes. Neuron 113:1525–1547.e15. DOI: 10.1016/j.neuron.2025.05.002

Gangarossa G, Longueville S, Bundel DD, Perroy J, Hervé D, Girault J-A, Valjent E. 2012. Characterization of dopamine D1 and D2 receptor-expressing neurons in the mouse hippocampus. Hippocampus 22:2199–2207. DOI: 10.1002/hipo.22044

Gauthier JL, Tank DW. 2018. A Dedicated Population for Reward Coding in the Hippocampus. Neuron 99:179–193.e7. DOI: 10.1016/j.neuron.2018.06.008

Green J, Bruno CA, Traunmüller L, Ding J, Hrvatin S, Wilson DE, Khodadad T, Samuels J, Greenberg ME, Harvey CD. 2023. A cell-type-specific error-correction signal in the posterior parietal cortex. Nature 620:366–373. DOI: 10.1038/s41586-023-06357-1

Gulyás AI, Szabó GG, Ulbert I, Holderith N, Monyer H, Erdélyi F, Szabó G, Freund TF, Hájos N. 2010. Parvalbumin-Containing Fast-Spiking Basket Cells Generate the Field Potential Oscillations Induced by Cholinergic Receptor Activation in the Hippocampus. The Journal of Neuroscience 30:15134.

Harvey RE, Robinson HL, Liu C, Oliva A, Fernandez-Ruiz A. 2023. Hippocampo-cortical circuits for selective memory encoding, routing, and replay. Neuron. DOI: 10.1016/j.neuron.2023.04.015

Holzbecher A, Kempter R. 2018. Interneuronal gap junctions increase synchrony and robustness of hippocampal ripple oscillations. European Journal of Neuroscience 48:3446–3465. DOI: 10.1111/ejn.14267

Huszár R, Zhang Y, Blockus H, Buzsáki G. 2022. Preconfigured dynamics in the hippocampus are guided by embryonic birthdate and rate of neurogenesis. DOI: 10.1101/2022.05.07.491015

Karunakaran S, Chowdhury A, Donato F, Quairiaux C, Michel CM, Caroni P. 2016. PV plasticity sustained through D1/5 dopamine signaling required for long-term memory consolidation. Nat Neurosci advance online publication. DOI: https://doi.org/10.1038/nn.4231%20http://www.nature.com/neuro/journal/vaop/ncurrent/abs/nn.4231.html%23supplementary-information

Keemink SW, Lowe SC, Pakan JMP, Dylda E, van Rossum MCW, Rochefort NL. 2018. FISSA: A neuropil decontamination toolbox for calcium imaging signals. Scientific Reports 8:3493. DOI: 10.1038/s41598-018-21640-2

Khan AG, Poort J, Chadwick A, Blot A, Sahani M, Mrsic-Flogel TD, Hofer SB. 2018. Distinct learning-induced changes in stimulus selectivity and interactions of GABAergic interneuron classes in visual cortex. Nature Neuroscience. DOI: 10.1038/s41593-018-0143-z

Ko H, Hofer SB, Pichler B, Buchanan KA, Sjostrom PJ, Mrsic-Flogel TD. 2011. Functional specificity of local synaptic connections in neocortical networks. Nature 473:87–91. DOI: http://www.nature.com/nature/journal/v473/n7345/abs/10.1038-nature09880-unlocked.html#supplementary-information

Kriener B, Hu H, Vervaeke K. 2022. Parvalbumin interneuron dendrites enhance gamma oscillations. Cell Reports 39:110948. DOI: 10.1016/j.celrep.2022.110948

Lagler M, Ozdemir AT, Lagoun S, Malagon-Vina H, Borhegyi Z, Hauer R, Jelem A, Klausberger T. 2016. Divisions of Identified Parvalbumin-Expressing Basket Cells during Working Memory-Guided Decision Making. Neuron 91:1390–1401. DOI: 10.1016/j.neuron.2016.08.010

Lee I, Yoganarasimha D, Rao G, Knierim JJ. 2004. Comparison of population coherence of place cells in hippocampal subfields CA1 and CA3. 430:456–459.

Lee S-H, Marchionni I, Bezaire M, Varga C, Danielson N, Lovett-Barron M, Losonczy A, Soltesz I. 2014. Parvalbumin-Positive Basket Cells Differentiate among Hippocampal Pyramidal Cells. Neuron 82:1129–1144. DOI: 10.1016/j.neuron.2014.03.034

Letzkus JJ, Wolff SBE, Lüthi A. 2015. Disinhibition, a Circuit Mechanism for Associative Learning and Memory. Neuron 88:264–276. DOI: 10.1016/j.neuron.2015.09.024

Mehta MR, Quirk MC, Wilson MA. 2000. Experience-Dependent Asymmetric Shape of Hippocampal Receptive Fields. Neuron 25:707–715. DOI: 10.1016/S0896-6273(00)81072-7

Mizuseki K, Diba K, Pastalkova E, Buzsaki G. 2011. Hippocampal CA1 pyramidal cells form functionally distinct sublayers. Nat Neurosci 14:1174–1181. DOI: http://www.nature.com/neuro/journal/v14/n9/abs/nn.2894.html#supplementary-information

Molina G, Mehra M, Islam MT, Dhanerawala ZM, Hu Z, Bano E, Solomon A, Han EB. 2026. Spatiotemporally Distinct Dopamine Domains in the Hippocampus. Journal of Neuroscience 46. DOI: 10.1523/JNEUROSCI.1395-25.2026, PMID: 41927486

Pelkey KA, Chittajallu R, Craig MT, Tricoire L, Wester JC, McBain CJ. 2017. Hippocampal GABAergic Inhibitory Interneurons. Physiological Reviews 97:1619–1747. DOI: 10.1152/physrev.00007.2017

Puighermanal E, Cutando L, Boubaker-Vitre J, Honoré E, Longueville S, Hervé D, Valjent E. 2017. Anatomical and molecular characterization of dopamine D1 receptor-expressing neurons of the mouse CA1 dorsal hippocampus. Brain Structure and Function 222:1897–1911. DOI: 10.1007/s00429-016-1314-x

Roth ED, Yu X, Rao G, Knierim JJ. 2012. Functional Differences in the Backward Shifts of CA1 and CA3 Place Fields in Novel and Familiar Environments. PLoS ONE 7:e36035. DOI: 10.1371/journal.pone.0036035

Shin J, Lee H-W, Jin S-W, Lee I. 2022. Subtle visual change in a virtual environment induces heterogeneous remapping systematically in CA1, but not CA3. Cell Reports 41:111823. DOI: 10.1016/j.celrep.2022.111823

Sosa M, Plitt MH, Giocomo LM. 2025. A flexible hippocampal population code for experience relative to reward. Nature Neuroscience 28:1497–1509. DOI: 10.1038/s41593-025-01985-4

Traub RD, Kopell N, Bibbig A, Buhl EH, LeBeau FEN, Whittington MA. 2001. Gap Junctions between Interneuron Dendrites Can Enhance Synchrony of Gamma Oscillations in Distributed Networks. The Journal of Neuroscience 21:9478–9486. DOI: 10.1523/JNEUROSCI.21-23-09478.2001

Valero M, Abad-Perez P, Gallardo A, Picco M, García-Hernandez R, Brotons J, Martínez-Félix A, Machold R, Rudy B, Buzsáki G. 2025. Cooperative actions of interneuron families support the hippocampal spatial code. Science 389:eadv5638. DOI: 10.1126/science.adv5638

Valero M, Cid E, Averkin RG, Aguilar J, Sanchez-Aguilera A, Viney TJ, Gomez-Dominguez D, Bellistri E, de la Prida LM. 2015. Determinants of different deep and superficial CA1 pyramidal cell dynamics during sharp-wave ripples. Nat Neurosci 18:1281–1290. DOI: https://doi.org/10.1038/nn.4074%20http://www.nature.com/neuro/journal/v18/n9/abs/nn.4074.html%23supplementary-information

Xu H-T, Han Z, Gao P, He S, Li Z, Shi W, Kodish O, Shao W, Brown KN, Huang K, Shi S-H. 2014. Distinct Lineage-Dependent Structural and Functional Organization of the Hippocampus. Cell 157:1552–1564. DOI: 10.1016/j.cell.2014.03.067

